# Stimulus-dependent redundancy between jasmonoyl-L-isoleucine receptors, OsCOI1b and OsCOI2, in the early jasmonate response of rice

**DOI:** 10.64898/2026.12.10.772423

**Authors:** Ryota Takahashi, Chinatsu Eda, Hideo Inagaki, Emi Yumoto, Koji Miyamoto

**Author notes:** **Correspondence:** Koji Miyamoto, Department of Integrated Science and Engineering, Faculty of Science and Engineering, Teikyo University, 1-1 Toyosatodai, Utsunomiya, Tochigi 320-8551, Japan.

## Abstract

Rice has three CORONATINE INSENSITIVE (COI) jasmonate receptors, OsCOI1a, OsCOI1b, and OsCOI2. OsCOI2 is regarded as the primary receptor, yet part of the jasmonate response persists in its absence, and no mutant lacking OsCOI2 together with an *OsCOI1* gene has been available. We generated an *oscoi1b oscoi2* double mutant and measured *RERJ1* and *OsJAZ10* transcript levels 30 min after wounding and 30 min after treatment with exogenous jasmonic acid (JA). After wounding, the transcript levels of the two genes in the single mutants were little affected, whereas those of the double mutant reached 39% and 22% of the wild-type level. After JA treatment, the loss of OsCOI2 alone was sufficient to lower the transcript levels, and those in the double mutant reached 5.2% and 9.8% of the wild-type level. OsCOI1b and OsCOI2 thus act redundantly in the early response, and the contribution of OsCOI2 depends on the stimulus.

Graphical abstract.

OsCOI1b and OsCOI2 act redundantly in the early jasmonate response of rice; OsCOI2 dominates after applied JA, but either suffices after wounding.

---

Jasmonates regulate growth, development, and defense in the plant, and their bioactive form, (+)-7-*iso*-jasmonoyl-L-isoleucine (JA-Ile), is perceived by a co-receptor complex formed by the F-box protein CORONATINE INSENSITIVE 1 (COI1) and JASMONATE ZIM-domain (JAZ) repressors (Fonseca et al. 2009; Sheard et al. 2010; Howe et al. 2018). JA-Ile is produced by conjugation of jasmonic acid (JA) to isoleucine, a reaction catalyzed by JAR1 in *Arabidopsis* (Staswick and Tiryaki 2004) and by two enzymes, OsJAR1 and OsJAR2, in rice (Wakuta et al. 2011). JA-Ile promotes the binding of COI1 to JAZ, and the bound JAZ proteins are then ubiquitinated by the SCF^COI1^ complex and degraded by the 26S proteasome, releasing MYC2 and other transcription factors from repression (Chini et al. 2007; Thines et al. 2007). In *Arabidopsis thaliana*, a single COI1 receptor mediates this perception, and its loss abolishes jasmonate responses and causes male sterility (Xie et al. 1998). Unlike *Arabidopsis*, monocot genomes encode several COI homologs, which fall into two clades, COI1 and COI2 (Qi et al. 2022). Rice has three *COI* genes, *OsCOI1a* (Os01g0853400), *OsCOI1b* (Os05g0449500), and *OsCOI2* (Os03g0265500), the last of which is also referred to as *OsCOI1c* (Lee et al. 2013; Cai et al. 2014). OsCOI1a and OsCOI1b, but not OsCOI2, restore jasmonate responses when expressed in the *Arabidopsis coi1* mutant. However, a point-mutant of OsCOI2, in which the histidine residue in the ligand-binding pocket is substituted by tyrosine, can complement the *coi1* mutant, suggesting a potential role of OsCOI2 as a JA-Ile receptor (Lee et al. 2013). RNA interference against the two *OsCOI1* genes impairs jasmonate signaling, resistance to chewing insects, and the growth–defense trade-off (Yang et al. 2012; Ye et al. 2012). The three receptors differ in the JAZ proteins they bind and in their affinity for JA-Ile (Okumura et al. 2023; Wang et al. 2023). OsCOI1b also has roles of its own in development: it interacts with OsJAZ1 (EG2) during spikelet development (Cai et al. 2014), and its loss delays leaf senescence (Lee et al. 2015). OsCOI1a and OsCOI1b together restrain inflorescence branching: loss of either raises spikelet number, loss of both raises it further, and the double mutant is complemented by either gene (Cao et al. 2026).

Knockout analysis has shown that OsCOI2 has the primary role in jasmonate perception in rice. In the leaves of *oscoi2*, more than 80% of the genes that methyl jasmonate (MeJA) regulates in the wild type lose their response, whereas only 10–20% do so in *oscoi1a* or *oscoi1b* (Inagaki et al. 2023); in roots, inhibition of crown root growth by jasmonate depends on OsCOI2 and not on OsCOI1a or OsCOI1b (Nguyen et al. 2023), and OsCOI2 has been described as the master switch of the root response (Cheaib et al. 2024). OsCOI2 does not, however, account for all jasmonate responses. About 17% of the genes induced by MeJA in wild-type leaves are still induced in at least one *oscoi2* line (Inagaki et al. 2023), the induction of *OsJAZ5, OsJAZ8, and OsMYC2* in roots is reduced rather than abolished (Nguyen et al. 2023), and shoot growth is still inhibited by JA in each of the single mutants (Inagaki et al. 2023). The receptors also contribute to herbivore resistance: eggs of the brown planthopper hatch at a higher rate and earlier on *oscoi1a*, *oscoi2*, and the *oscoi1a oscoi1b* double mutant than on the wild type, though not on *oscoi1b*, and after infestation the *oscoi1a oscoi1b* and *oscoi2* mutants show distinct transcriptional changes (Wang et al. 2023).

Which receptor carries the responses that remain in *oscoi2* is not known, because no mutant lacking OsCOI2 together with an OsCOI1 gene has been available: attempts to recover such combinations from crosses have failed (Inagaki et al. 2023), and a triple mutant could not be constructed, as the line is sterile (Wang et al. 2023). Double and triple mutants will be needed to separate the functions of the three receptors (Miyamoto 2026). The time scale of the work so far is a second limitation. Responses have been measured 6 h to 4 days after the hormone was applied (Inagaki et al. 2023; Nguyen et al. 2023; Wang et al. 2023; Cheaib et al. 2024), and even where the stimulus was the insect itself rather than an applied hormone, the comparison was made 24 h after infestation (Wang et al. 2023). Wounding, in contrast, raises endogenous JA and JA-Ile within 30 min, JA-Ile reaching its maximum at that time (Fukumoto et al. 2013; Shimizu et al. 2013), and wound-responsive transcription in rice has been followed from 15 min after wounding (Chen et al. 2025), but the rice *COI* mutants have not been examined on this time scale.

Here, we generated an *oscoi1b oscoi2* double mutant by crossing the two single mutants (Inagaki et al. 2023) and compared the induction of the jasmonate-responsive genes *RERJ1* and *OsJAZ10* at 30 min after wounding and 30 min after treatment with exogenous JA in the single mutants, in *oscoi1a oscoi1b*, and in *oscoi1b oscoi2*. Loss of OsCOI1b or of OsCOI2 alone had little effect on the wound response, whereas loss of both reduced it severely, showing that the two receptors act redundantly. After JA treatment, by contrast, loss of OsCOI2 alone was already sufficient to reduce the induction, so the relative contribution of OsCOI2 depends on how the jasmonate signal arises.

## Materials and methods

### Plant materials and growth conditions

*Oryza sativa* L. cv. Nipponbare was used as the wild type (WT), except in experiments with *cpm2*, in which the parental cultivar Nihonmasari was used as the WT. The *oscoi1b* (#3), *oscoi2* (#1), and *oscoi1a oscoi1b* mutants were described previously (Inagaki et al. 2023) (gene IDs: *OsCOI1a*, Os01g0853400; *OsCOI1b*, Os05g0449500; *OsCOI2*, Os03g0265500). The *oscoi1b oscoi2* double mutant was obtained in this study by crossing *oscoi1b* #3 with *oscoi2* #1. Progeny were screened by amplifying the region containing the CRISPR/Cas9 target site and digesting the product with *Sac*I for *OsCOI1b* or *Bsr*I for *OsCOI2*, the recognition sites of which are lost in the respective mutant alleles, and homozygosity for both mutations was confirmed by direct sequencing (Fig. 1a); the genotype of the plants used in the experiments was confirmed again by sequencing. Primers are listed in Table S1. The jasmonate-deficient mutant *cpm2*, which carries a deletion in *OsAOC* (Os03g0438100; Riemann et al. 2013), and the JA-Ile-deficient mutant *osjar1-2*, which carries a *Tos17* insertion in *OsJAR1* (Os05g0586200; Shimizu et al. 2013), hereafter referred to as *osjar1*, were also used.

**Fig. 1.**
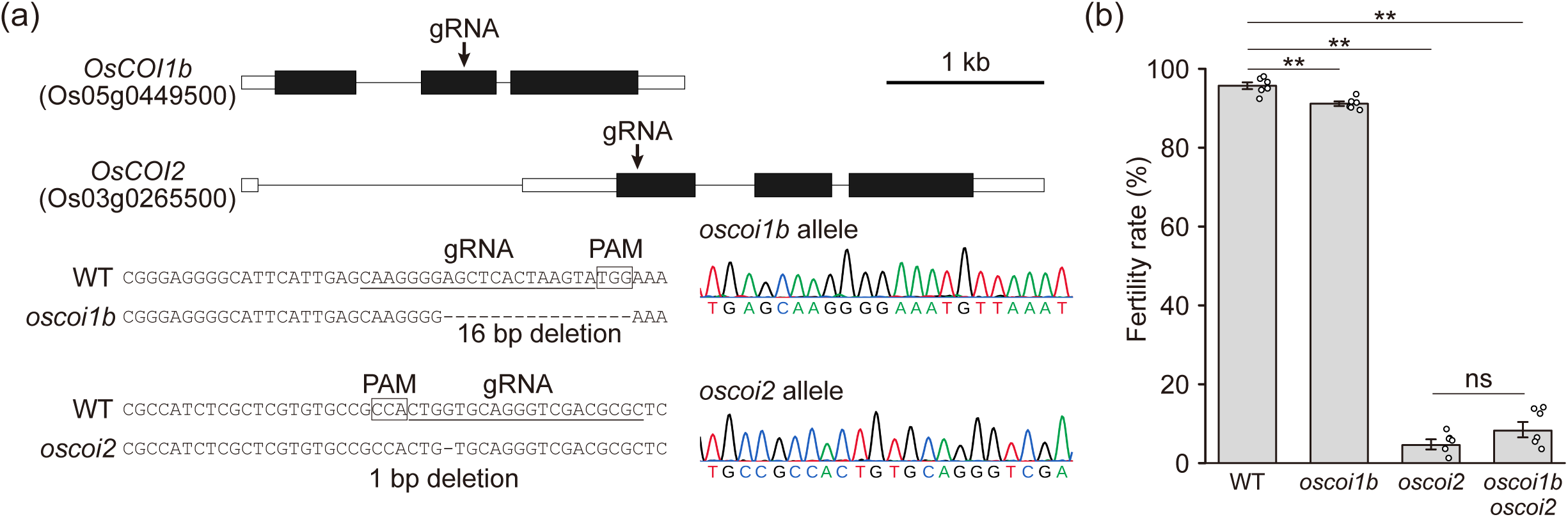
Generation of the *oscoi1b oscoi2* double mutant and its fertility rate. (a) Structures of *OsCOI1b* (Os05g0449500) and *OsCOI2* (Os03g0265500) and the mutations in *oscoi1b* #3 and *oscoi2 #1* (Inagaki et al. 2023). Filled and open boxes indicate coding and untranslated regions, respectively, and lines indicate introns. Arrows indicate the gRNA target sites. Lower panels show the wild-type and mutant sequences around the target sites, with the gRNA (line) and the PAM (box); dashes indicate deleted bases. Chromatograms show the corresponding sequences of the *oscoi1b oscoi2* double mutant. (b) Fertility rates of WT, *oscoi1b*, *oscoi2*, and *oscoi1b oscoi2*. Bars show geometric means ± geometric SE (n = 6 plants), calculated on the natural-log scale, and circles show individual plants. Horizontal bars indicate the comparisons tested (Welch’s *t*-test with Holm correction within the panel; \*\**P* < 0.01; ns, not significant). **Alt text:** Gene structures of *OsCOI1b* and *OsCOI2* with the gRNA target sites, the wild-type and mutant sequences around each target site showing a 16-bp and a 1-bp deletion, and sequencing chromatograms of the double mutant; and a bar graph of fertility rate showing high fertility in the wild type and *oscoi1b* and low fertility in *oscoi2* and *oscoi1b oscoi2*.

Rice plants were grown in a composite soil (Bonsoru No. 2, Sumitomo Chemical, Tokyo, Japan, or Ryujo Ace, Kanto Nousan, Tochigi, Japan) under natural daylight in a glasshouse at Teikyo University (Utsunomiya, Tochigi, Japan; 36.60°N, 139.88°E) as described previously (Inagaki et al. 2023). For the experiments with the wild type alone, seeds were germinated under continuous white fluorescent light (approximately 100 µmol m^−2^ s^−1^) at 25 °C, in tap water. Seeds for all experiments involving mutants were surface-sterilized with diluted commercial bleach and germinated on 0.8% (w/v) agar, at 25 °C except for the seed fertility measurements and the 24-h wounding experiment, for which germination was at 30 °C. Seedlings were transplanted to soil about 1 week after germination.

### Wounding and JA treatments

The largest fully expanded leaf was taken from plants 30–60 days after sowing and cut into segments of 2–3 cm for wounding, or punched into 6-mm disks for JA treatment. The segments or disks were floated on distilled water in a glass Petri dish and kept under white fluorescent light (approximately 100 µmol m^−2^ s^−1^) at 25 °C for 1 day to allow recovery from cutting. Wounding was then applied by piercing the segments with a spiked needle holder, and the segments were returned to the distilled water and kept in the light at 25 °C; samples were taken immediately before wounding (0 min) and 30 min after it. For JA treatment, disks were transferred to distilled water containing 100 µM (±)-JA and 0.1% (v/v) DMSO and sampled 30 min later; control disks were treated in the same way with distilled water containing 0.1% (v/v) DMSO. Disks were taken directly from the treatment solution and frozen without rinsing. The two stimuli therefore had different controls: the sample taken before wounding, and the mock-treated sample. Each replicate consisted of one leaf segment or five leaf disks taken from the same plant; where more material was needed, segments or disks from several plants were pooled and assigned to the replicates at random.

### Quantification of JA and JA-Ile

Leaf samples (5–25 mg fresh weight) were frozen in liquid nitrogen and ground with zirconia beads. The ground tissue was extracted with 2 mL of 80% (v/v) aqueous methanol containing [^2^H_5_]-JA (Nacalai Tesque, Kyoto, Japan), [^13^C_6_]-(−)-JA-Ile, and [^13^C_6_]-(+)-JA-Ile (10 ng each) as internal standards (Miyamoto et al. 2019). [^13^C_6_]-JA-Ile was prepared from (±)-MeJA and [^13^C_6_]-isoleucine, and its stereoisomers were separated by HPLC (Jikumaru et al. 2004; Riemann et al. 2013). Each purified isomer was weighed and serially diluted to 1 ng/µL. The extract was passed through a Bond Elut C18 cartridge (100 mg, 3 mL; Agilent Technologies), and the 80% methanol fraction was evaporated to dryness. The residue was dissolved in 250 µL of methanol, mixed with 250 µL of water, and analyzed by LC-ESI-MS/MS as described previously (Miyamoto et al. 2016). Endogenous levels were calculated from the ratio of the peak area of each compound to that of the corresponding internal standard. Because (−)-JA-Ile and (+)-7-*iso*-JA-Ile were not separated under the LC-MS/MS conditions used in this study, their combined peak is referred to as natural JA-Ile. The racemic (±)-JA used for the treatments also contains the unnatural enantiomers (+)-JA and (−)-7-*iso*-JA, from which (+)-JA-Ile and (−)-7-*iso*-JA-Ile can be formed; their combined peak, likewise unresolved, is referred to as non-natural JA-Ile and was identified by co-elution with the [^13^C_6_]-(+)-JA-Ile standard. The enantiomers of JA itself are not resolved under these conditions, so the JA values obtained after treatment with racemic (±)-JA represent the sum of both enantiomers, whereas those after wounding represent the endogenous, natural enantiomer.

### RNA extraction and RT-qPCR

Total RNA was extracted from the frozen samples with Sepasol-RNA I Super G (Nacalai Tesque) and used for cDNA synthesis with the PrimeScript RT reagent Kit with gDNA Eraser (Perfect Real Time) (Takara Bio, Shiga, Japan), starting from 1 µg of total RNA. RT-qPCR was performed as described previously (Inagaki et al. 2023) on an Applied Biosystems 7500 Fast Real-Time PCR System (Thermo Fisher Scientific, Waltham, MA, USA) with THUNDERBIRD Next SYBR qPCR Mix (Toyobo, Osaka, Japan) and 0.2 µM of each primer; each sample was measured in two technical replicates and their mean Ct was used. Primer sequences are given in Table S1. Transcript levels were normalized to that of the ubiquitin domain-containing protein gene *OsUBQ* (Os10g0542200) and expressed as relative values using the 2^-ΔΔCt^ method. Gene IDs (RAP-DB): *RERJ1*, Os04g0301500; *OsJAZ10*, Os03g0181100 (MSU/RGAP locus LOC_Os03g08330), named according to Ye et al. (2009); the same gene was referred to as *OsJAZ4* in Shimizu et al. (2013).

### Seed fertility

Plants of the wild type, *oscoi1b*, *oscoi2*, and *oscoi1b oscoi2* were grown side by side. About 6 months after sowing, all seeds were collected from each plant, and the fertility rate was calculated as the number of filled seeds divided by the total number of seeds (six plants per genotype).

### Statistical analysis

All analyses were performed in R 4.5.1 (R Core Team 2025) using base functions only. Welch’s *t*-test (two-sided, unequal variances) was used for comparisons between two groups, and the Holm correction was applied to the comparisons of one panel of one experiment as one family; where a panel contained more than one experiment, the experiments were corrected separately, and in Fig. 5 and Fig. S3 the family was the whole figure. Welch’s one-way ANOVA across all groups of a panel is also reported in Table S2. Asterisks in the figures denote the Holm-adjusted *P* value (\**P* < 0.05, \*\**P* < 0.01); ns, not significant. All P values, the groups compared, and the number of replicates are given in Table S2. Because transcript levels span several orders of magnitude, they were analyzed as log_2_(2^−ΔΔCt^), which differs from ΔCt only by a constant and a change of sign. The values plotted are 2^−ΔΔCt^ expressed relative to the geometric mean of the three control samples of the wild type of the same experiment and gene, and are shown as geometric means with the SE calculated on the log_2_ scale and back-transformed to the original scale. Because this normalization constant is common to all samples of an experiment, it does not affect any *P* value. The comparisons made in each panel were: the control versus the treated sample within each genotype; the wild type versus each mutant after treatment; and, in the panels containing the double mutant, each single mutant versus the double mutant. Jasmonate amounts were analyzed untransformed, in ng per mg fresh weight, and are shown as arithmetic means ± SE. Compounds that were not detected were plotted as zero; because these zeros record non-detection rather than a measured concentration, a comparison was not made when one of the two groups was below the detection limit in every replicate. Fertility rates were analyzed on the natural-log scale and are shown as geometric means with the geometric SE.

There were three biological replicates for the expression and jasmonate measurements and six plants for the fertility measurement. The data and the scripts that generate every figure and every *P* value are available as described under Data availability.

## Results

### Loss of OsCOI1b does not further reduce fertility in the absence of OsCOI2

To investigate the functional redundancy and differences between OsCOI1b and OsCOI2, we crossed *oscoi1b* #3 and *oscoi2* #1, which carry a 16-bp and a 1-bp deletion at the respective gRNA target sites (Inagaki et al. 2023), and isolated a plant homozygous for both mutations (Fig. 1a). The genotype of the double mutant was confirmed by direct sequencing of both loci (Fig. 1a). Neither this combination nor *oscoi1a oscoi2* had been recovered previously, because the segregation of *oscoi2* is distorted (Inagaki et al. 2023); here the *oscoi1b oscoi2* combination was obtained by extensive genotyping of the progeny, whereas crosses with two independent *oscoi1a* lines yielded plants heterozygous for both mutations but no double homozygote.

We then compared the fertility rate of the double mutant with those of the two single mutants and the wild type (Fig. 1b). The fertility rate of *oscoi1b* was slightly but significantly lower than that of the wild type (91.1% and 95.7%, respectively; *P* < 0.01), whereas *oscoi2* showed a severe reduction in fertility (4.6%; *P* < 0.01), as reported previously (Inagaki et al. 2023). The *oscoi1b oscoi2* double mutant showed a fertility rate of 8.2%, which did not differ significantly from that of *oscoi2*. Thus, the loss of OsCOI1b does not further reduce fertility in the absence of OsCOI2.

### *RERJ1* and *OsJAZ10* are induced within 30 min after wounding in a JA-Ile-dependent manner

*RERJ1* encodes a bHLH transcription factor whose transcript accumulates in wounded rice leaves within 15 min and peaks at 30 min (Kiribuchi et al. 2004; Kiribuchi et al. 2005; Miyamoto et al. 2013), and *OsJAZ10* is the *JAZ* gene most strongly induced by OsMYC2, which binds a G-box-like element in the *OsJAZ10* promoter (Uji et al. 2016). To follow the early response to wounding, we first measured jasmonates in wild-type leaf segments (Fig. 2a). JA increased within 15 min and remained high until 60 min, whereas natural JA-Ile reached its maximum at 30 min and declined thereafter. The same time course was obtained in two further independent experiments. We therefore sampled 30 min after wounding in the experiments described below.

**Fig. 2.**
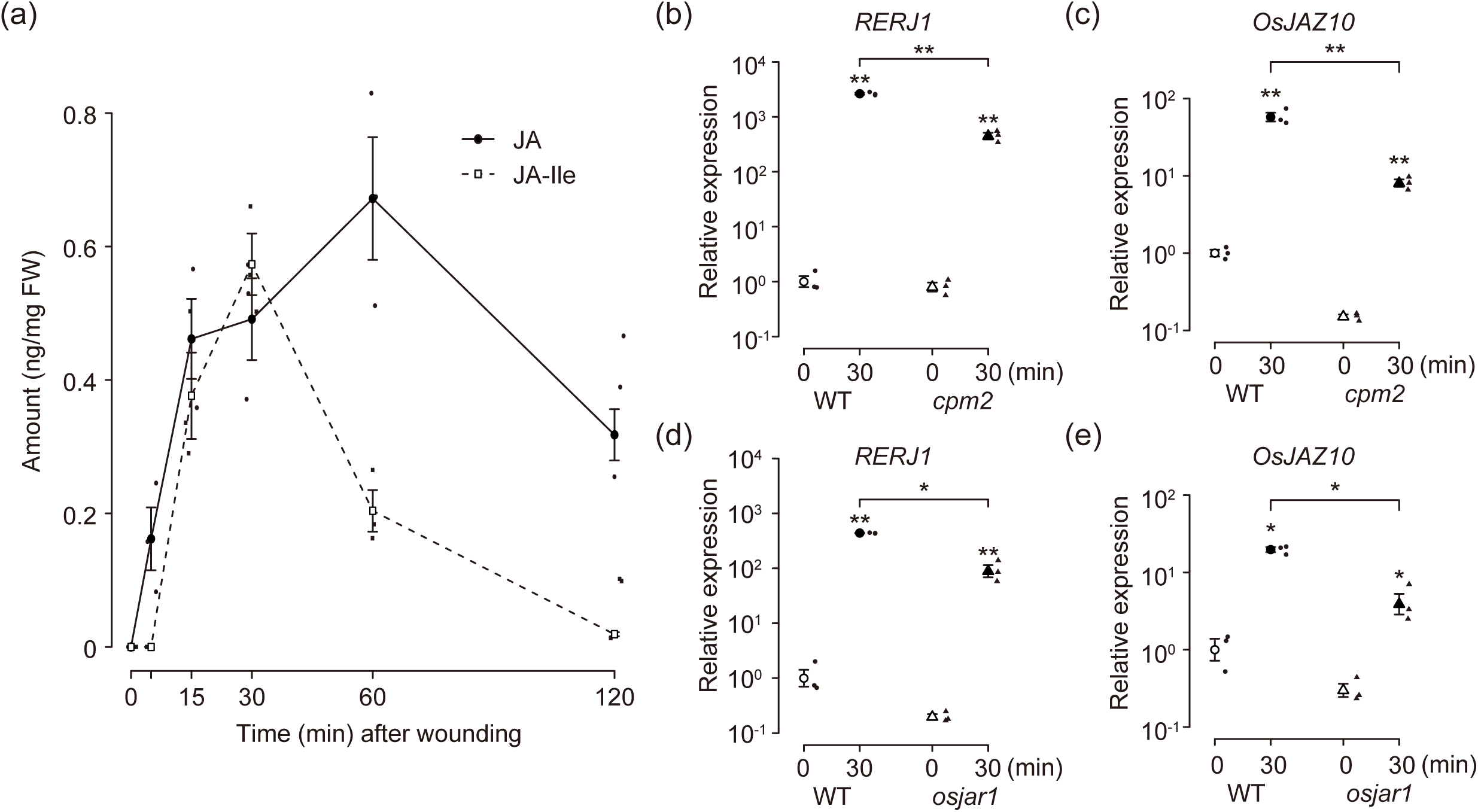
Accumulation of JA and natural JA-Ile after wounding and the jasmonate-dependent expression of *RERJ1* and *OsJAZ10*. (a) JA (filled circles, solid line) and natural JA-Ile (open squares, dashed line) in wild-type leaf segments after wounding. Values are means ± SE (*n* = 3 biological replicates); small symbols show the individual replicates. Compounds that were not detected are plotted as zero. One of three independent experiments is shown. (b-e) *RERJ1* (b, d) and *OsJAZ10* (c, e) 0 and 30 min after wounding in the wild type and *cpm2* (b, c) or *osjar1* (d, e). Circles, wild type; triangles, mutant; open symbols, 0 min; filled symbols, 30 min; small symbols, the individual replicates. Transcript levels were normalized to *OsUBQ* and are expressed relative to the geometric mean of the wild type at 0 min of the same experiment; note the logarithmic scale. Points show geometric means and error bars show the SE on the log2 scale, back-transformed to the original scale (*n* = 3 biological replicates). Asterisks above the 30-min points indicate the change after wounding within each genotype, and brackets indicate the difference between the wild type and the mutant at 30 min (Welch’s *t*-test on ΔCt with Holm correction within each panel; \**P* < 0.05, \*\**P* < 0.01). *cpm2* and *osjar1* were analyzed in separate experiments, each with its own wild-type control (the wild type for *cpm2* is its parental cultivar Nihonmasari); the two panels of each gene share the same axis. Similar results were obtained in an independent experiment for each mutant (Table S2). **Alt text:** A time course showing that JA rises within 15 min after wounding and stays high to 60 min while natural JA-Ile peaks at 30 min, and four logarithmic plots showing that *RERJ1* and *OsJAZ10* are strongly induced 30 min after wounding in the wild type and reach much lower levels in the jasmonate-deficient *cpm2* and the JA-Ile-deficient *osjar1*.

We next examined the two marker genes at this time point in mutants deficient in jasmonate biosynthesis or in JA-Ile formation (Fig. 2b-e). Wounding induced *RERJ1* by more than two orders of magnitude and *OsJAZ10* by more than one order of magnitude in the wild type (*P* < 0.05). In *cpm2*, which carries a deletion in *OsAOC* and is deficient in jasmonate biosynthesis (Riemann et al. 2013), the transcript levels 30 min after wounding were 17% (*RERJ1*) and 14% (*OsJAZ10*) of those in the wild type (*P* < 0.01; Fig. 2b, c). In *osjar1*, which is deficient in the conjugation of JA to Ile, they were 20% for both genes (*P* < 0.05; Fig. 2d, e), in agreement with the reduced expression of *RERJ1* and *OsJAZ* genes reported for this mutant (Shimizu et al. 2013); the levels in *osjar1* before wounding were also lower than in the wild type. Both genes were nevertheless induced by wounding in the two mutants (*P* < 0.05). Neither mutant is entirely without JA-Ile: *cpm2* retains small amounts of JA and JA-Ile, the JA arising non-enzymatically from allene oxide (Riemann et al. 2013), and in *osjar1-2* a trace of JA-Ile remains after wounding (below 2 ng/g FW, against a peak of 62 ng/g FW in the wild type), attributed to OsJAR2 or to other GH3 enzymes (Wakuta et al. 2011; Shimizu et al. 2013). JA itself accumulates to higher levels in *osjar1* than in the wild type (Shimizu et al. 2013), so the residual induction does not reflect a shortage of the precursor. These results show that the amount of *RERJ1* and *OsJAZ10* transcript present 30 min after wounding depends largely on JA and JA-Ile, and that the two genes can be used as markers of the early JA-Ile response.

### OsCOI1b and OsCOI2 act redundantly in the early wound response

To examine how the three COI receptors contribute to this response, we wounded leaf segments of the COI mutants and measured the two marker genes 30 min later (Fig. 3). Both genes were induced in every genotype tested (*P* < 0.05).

**Fig. 3.**
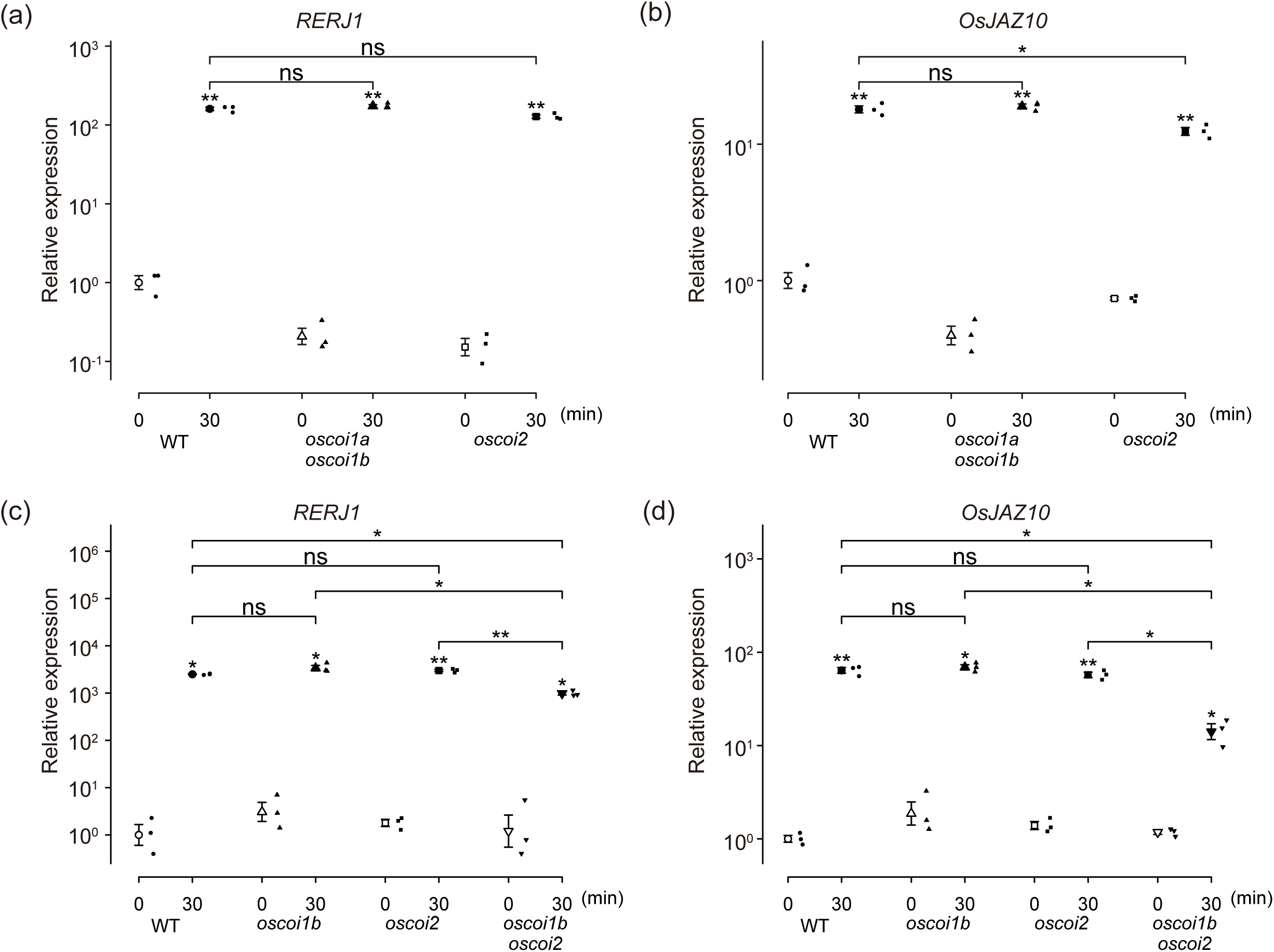
Wound-induced expression of *RERJ1* and *OsJAZ10* in the COI mutants. Leaf segments were wounded and sampled 0 and 30 min later. (a, b) WT, *oscoi1a oscoi1b*, and *oscoi2*. (c, d) WT, *oscoi1b*, *oscoi2*, and *oscoi1b oscoi2*. *RERJ1* (a, c) and *OsJAZ10* (b, d). Open symbols, 0 min; filled symbols, 30 min; small symbols, the individual replicates. Transcript levels were normalized to *OsUBQ* and are expressed relative to the geometric mean of the wild type at 0 min of the same experiment; note the logarithmic scale. Points show geometric means and error bars show the SE on the log2 scale, back-transformed to the original scale (*n* = 3 biological replicates). Asterisks above the 30-min points indicate the change after wounding within each genotype, and the brackets the differences between genotypes at 30 min (Welch’s *t*-test on ΔCt with Holm correction within each panel; \**P* < 0.05, \*\**P* < 0.01; ns, not significant). (a, b) and (c, d) are from separate experiments, each with its own wild-type control, and each panel has its own axis. The independent experiment for each set of genotypes gave similar results and is shown in Fig. S1a-d (Table S2). **Alt text:** Four logarithmic plots of *RERJ1* and *OsJAZ10* expression before and 30 min after wounding. Both genes are strongly induced in all genotypes. The levels reached in *oscoi1a oscoi1b*, *oscoi1b*, and *oscoi2* are close to those in the wild type, whereas in the *oscoi1b oscoi2* double mutant they are about one third and one fifth of the wild-type levels.

We first examined *oscoi1a oscoi1b*, in which both members of the OsCOI1 clade are disrupted, together with *oscoi2* (Fig. 3a, b). In *oscoi1a oscoi1b*, the transcript levels 30 min after wounding were not significantly different from those in the wild type for either gene (1.1-fold for both; ns). In *oscoi2*, the level of *RERJ1* was also not significantly different from that in the wild type (0.80-fold; ns), whereas that of *OsJAZ10* was 0.69-fold (*P* < 0.05); a similar reduction (0.70-fold) was obtained in an independent experiment but was not significant there (Fig. S1a, b; Table S2).

We then examined *oscoi1b*, *oscoi2*, and the *oscoi1b oscoi2* double mutant (Fig. 3c, d). Neither single mutant differed significantly from the wild type for either gene (0.90- to 1.35-fold; ns). In the double mutant, in contrast, the levels were 39% (*RERJ1*) and 22% (*OsJAZ10*) of those in the wild type (*P* < 0.05). The levels in the double mutant were also lower than in either single mutant (0.20- to 0.33-fold; *P* < 0.05), although in the independent experiment this was significant for the comparison with *oscoi1b* but not with *oscoi2* (Fig. S1c, d; Table S2). Both genes were nevertheless still strongly induced in the double mutant (818-fold and 12-fold; *P* < 0.05).

In *oscoi1b*, *oscoi2*, and *oscoi1b oscoi2*, the amounts of JA and natural JA-Ile 30 min after wounding were within 17% of those in the wild type and did not differ significantly from them (Fig. S2b); the reduced expression in the double mutant is therefore unlikely to be due to a reduced supply of the hormone. In *oscoi1a oscoi1b*, the JA content was 0.55-fold that of the wild type in the experiment shown (*P* < 0.05), whereas natural JA-Ile did not differ significantly (Fig. S2a). In an independent experiment, which showed larger within-group variation, the amounts in this mutant were instead higher than in the wild type (Table S2); the present data therefore do not establish a consistent effect of this genotype on jasmonate accumulation.

Thus, among the genotypes examined, the transcript levels of *RERJ1* and *OsJAZ10* 30 min after wounding were reduced only when both OsCOI1b and OsCOI2 were lost, and in the double mutant the transcript levels of the two genes were lower than in either single mutant.

### OsCOI2 plays the major role in the early response to exogenous JA, with OsCOI1b contributing in its absence

To ask whether the same two receptors mediate the response to exogenously applied JA, we floated leaf disks of the wild type and the *COI* mutants on an aqueous solution of 100 µM (±)-JA, or on the control solution containing 0.1% DMSO, and measured the two marker genes 30 min later (Fig. 4). JA increased the transcript levels of both genes in the wild type, by 5.9-fold (*RERJ1*) and 5.3-fold (*OsJAZ10*) in the experiment shown in Fig. 4a, b (*P* < 0.01), and by 5.8– and 9.1-fold in the experiment shown in Fig. 4c, d (ns). In the independent experiment performed for each set of genotypes, the increase was similar (3.0- to 5.6-fold; *P* < 0.05; Table S2). The induction was smaller than that produced by wounding, where the same genes increased by one to two orders of magnitude (Fig. 3).

**Fig. 4.**
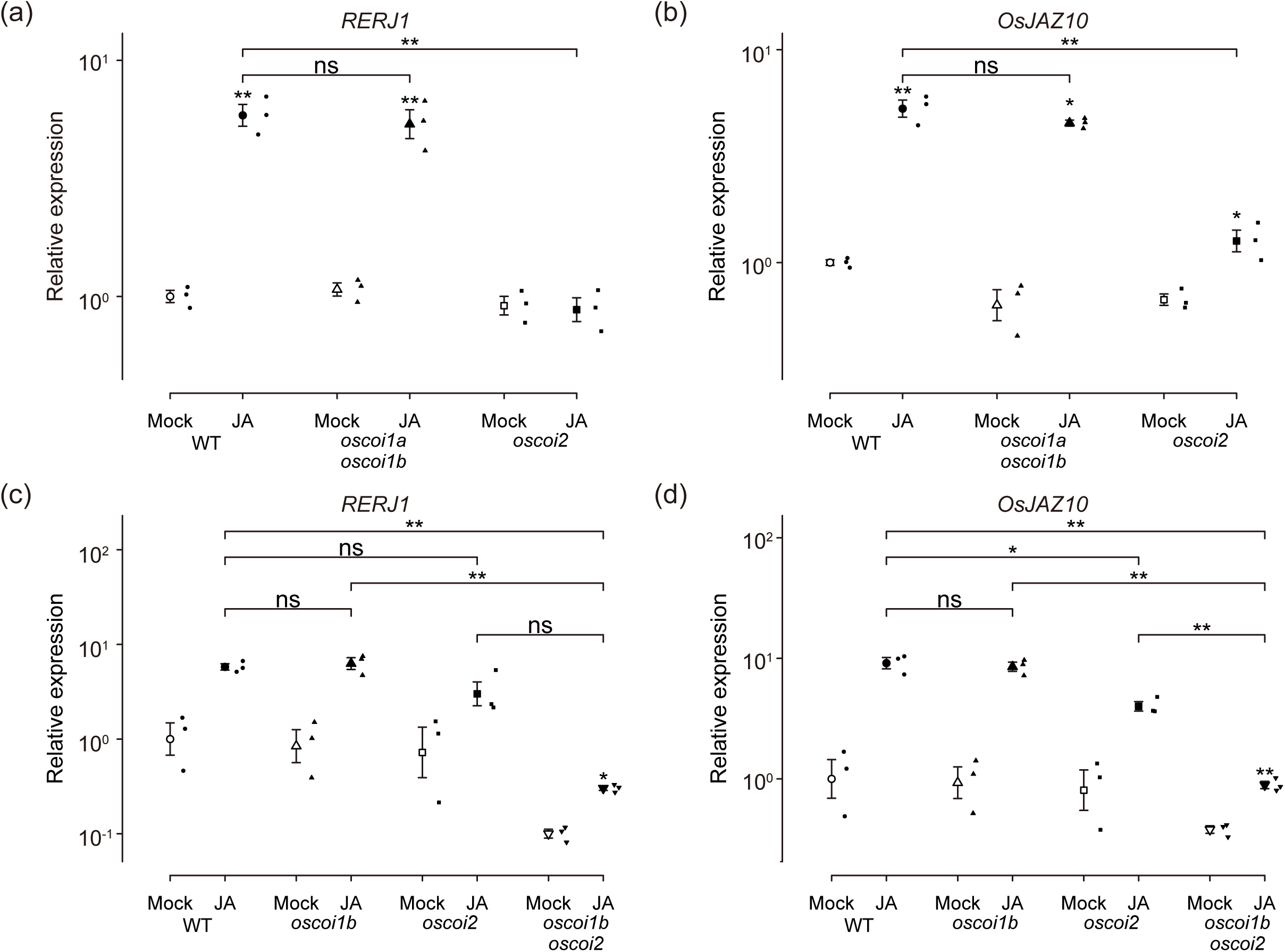
JA-induced expression of *RERJ1* (a, c) and *OsJAZ10* (b, d) in the COI mutants. Leaf disks were floated on distilled water containing 100 µM (±)-JA in 0.1% (v/v) DMSO (JA) or 0.1% (v/v) DMSO alone (Mock) and sampled 30 min later. (a, b) WT, *oscoi1a oscoi1b*, and *oscoi2*. (c, d) WT, *oscoi1b*, *oscoi2*, and *oscoi1b oscoi2*. Open symbols, mock; filled symbols, JA; small symbols, the individual replicates. Transcript levels were normalized to *OsUBQ* and are expressed relative to the geometric mean of the mock-treated wild type of the same experiment; note the logarithmic scale. Points show geometric means and error bars show the SE on the log2 scale, back-transformed to the original scale (n = 3 biological replicates). Asterisks above the JA points indicate the difference between the mock and JA treatments within each genotype and are shown only where it was significant; the brackets indicate the differences between genotypes after JA treatment (Welch’s *t*-test on ΔCt with Holm correction within each panel; \**P* < 0.05, \*\**P* < 0.01; ns, not significant). (a, b) and (c, d) are from separate experiments, each with its own wild-type control, and each panel has its own axis. The independent experiment for each set of genotypes gave similar results and is shown in Fig. S1e-h (Table S2). **Alt text:** Four logarithmic plots of *RERJ1* and *OsJAZ10* expression after mock and JA treatment. Both genes are induced by JA in the wild type, in *oscoi1a oscoi1b*, and in *oscoi1b*, whereas the levels reached in *oscoi2* are lower and those in the *oscoi1b oscoi2* double mutant are about one twentieth and one tenth of the wild-type levels.

We first examined *oscoi1a oscoi1b* together with *oscoi2* (Fig. 4a, b). In *oscoi1a oscoi1b*, the transcript levels 30 min after JA treatment were not significantly different from those in the wild type for either gene (0.92-fold for *RERJ1* and 0.86-fold for *OsJAZ10*; ns), and both genes were induced as in the wild type (5.0– and 7.2-fold; *P* < 0.05). In *oscoi2*, in contrast, the levels reached were 15% (*RERJ1*) and 24% (*OsJAZ10*) of those in the wild type (*P* < 0.01); *RERJ1* was not induced at all (0.96-fold; ns), whereas *OsJAZ10* was still induced 1.9-fold (*P* < 0.05). Reductions in the same direction were obtained in an independent experiment (38% and 43%), although they were not significant there (Fig. S1e, f; Table S2).

We then examined *oscoi1b*, *oscoi2*, and the *oscoi1b oscoi2* double mutant (Fig. 4c, d). In *oscoi1b*, transcript levels did not differ significantly from those in the wild type for either gene (1.08– and 0.93-fold; ns). In *oscoi2*, the levels were 52% (*RERJ1*) and 44% (*OsJAZ10*) of those in the wild type, significantly so for *OsJAZ10* (*P* < 0.05); in an independent experiment, the corresponding values were 16% and 29% (*P* < 0.05; Fig. S1g, h; Table S2). In the double mutant, the levels were 5.2% (*RERJ1*) and 9.8% (*OsJAZ10*) of those in the wild type (*P* < 0.01) and were also lower than in either single mutant (0.048- to 0.22-fold; *P* < 0.01), except for the comparison with *oscoi2* for *RERJ1*, which was not significant in the experiment shown (0.10-fold, *P* = 0.080) but was in the independent experiment (0.21-fold, *P* < 0.01; Table S2). The mock level of the double mutant was itself lower than that of the wild type (0.10 for *RERJ1* and 0.38 for *OsJAZ10*; 0.038 and 0.12 in the independent experiment; Table S2), so the level reached after JA treatment reflects both a lower starting point and a smaller response. Before wounding, by contrast, the levels in the double mutant were close to those of the wild type (1.20 for *RERJ1* and 1.18 for *OsJAZ10*; 0.60 and 1.00 in the independent experiment; Fig. 3c, d and Fig. S1c, d), so the same reservation does not apply to the wounding experiment. A small induction nevertheless remained in the *oscoi1b oscoi2* double mutant (3.0-fold for *RERJ1* and 2.3-fold for *OsJAZ10*; *P* < 0.05); a residual induction of similar size was obtained in the independent experiment but was not significant there (Fig. S1g, h; Table S2).

Thus, in contrast to wounding, the loss of OsCOI2 alone was sufficient to reduce the transcript levels of *RERJ1* and *OsJAZ10* at 30 min after JA treatment, and the response was almost abolished only when OsCOI1b was lost together with OsCOI2.

### JA-Ile levels do not explain the stimulus-dependent contribution of OsCOI2

The contribution of OsCOI2 was much larger for exogenous JA than for wounding. To ask whether this difference could be explained by the amount of JA-Ile formed, we measured JA and natural JA-Ile in the wild type at 30 min after each stimulus (Fig. 5). The JA content of the JA-treated leaf disks was 85-fold that of the wounded leaf segments (25.6 and 0.30 ng/mg FW; *P* < 0.01; Fig. 5a), as expected when JA is supplied from the medium; because the enantiomers of JA are not resolved under the measurement conditions of this study, this value includes the non-natural enantiomer of the racemic JA applied, so the natural enantiomer may account for about half of it. Because the disks were not rinsed before freezing, this value is the total JA recovered from the tissue and includes applied JA carried over on the surface and in the apoplast; it is therefore an upper bound on the amount present within the cells. Natural JA-Ile, in contrast, differed by less than 1.4-fold: the level in the JA-treated disks was 0.74-fold that in the wounded segments (0.46 and 0.63 ng/mg FW; *P* < 0.05; Fig. 5b). In an independent experiment, the difference was in the opposite direction and was not significant (1.18-fold, 0.78 and 0.66 ng/mg FW; Fig. S3a, b). The two experiments thus agree that the two treatments give similar amounts of natural JA-Ile, but not on which of them gives more. Because the JA applied was racemic, non-natural JA-Ile can also be formed. It was not detected in any sample of the experiment shown, and in the independent experiment it was detected in two of the three JA-treated replicates, where it amounted to 1.5% of natural JA-Ile (0.012 against 0.78 ng/mg FW; Fig. S3c). It was not detected after wounding in either experiment.

**Fig. 5.**
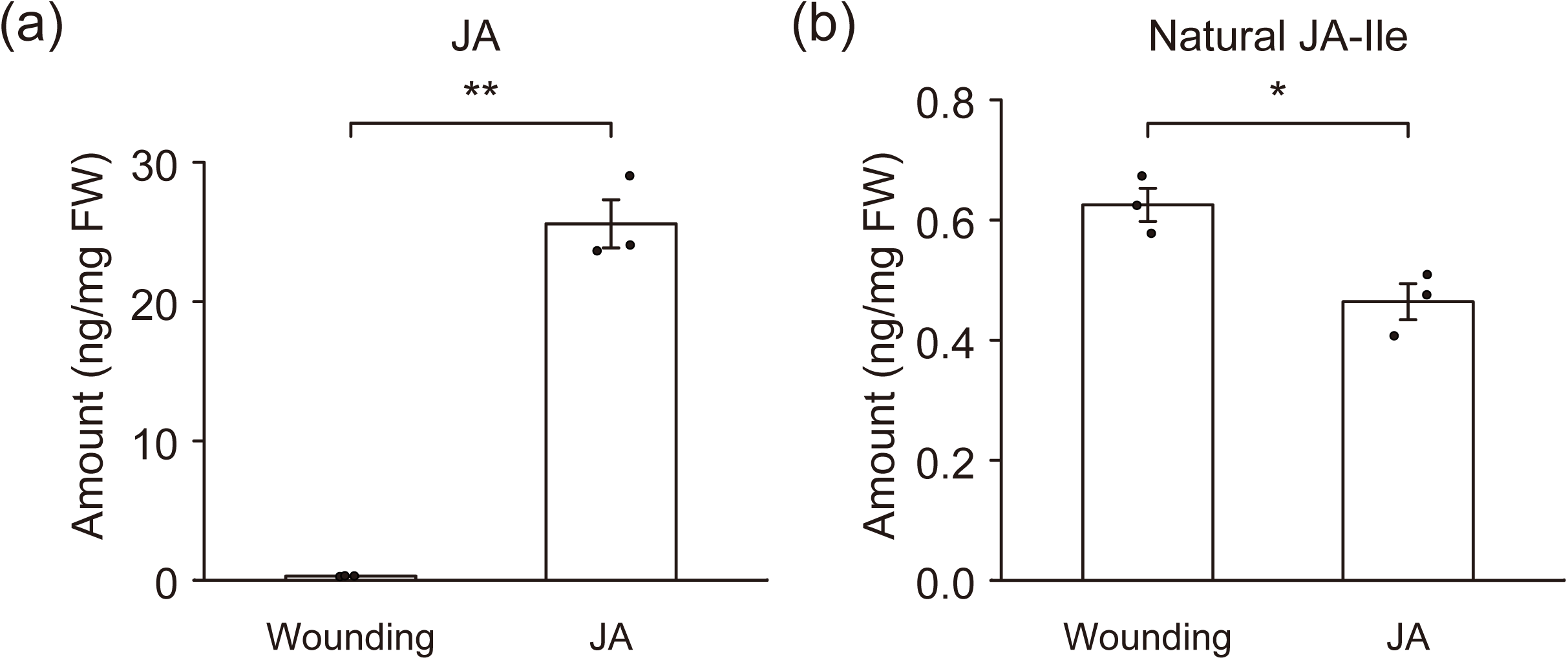
Accumulation of JA and natural JA-Ile after wounding and JA treatment. (a) JA. (b) Natural JA-Ile. Leaf segments of the wild type were wounded and sampled 30 min later, and leaf disks of the wild type were floated on distilled water containing 100 µM (±)-JA and sampled 30 min later. Bars show means ± SE and the small symbols the individual replicates (n = 3 biological replicates). Brackets indicate the comparison between the two treatments (Welch’s *t*-test with Holm correction within the figure, both compounds forming one family; \**P* < 0.05, \*\**P* < 0.01). Control samples were not taken in this experiment; in an independent experiment, shown in Fig. S3, neither compound was detected in unwounded leaf segments or in leaf disks floated on the control solution containing 0.1% DMSO. Non-natural JA-Ile was not detected in any sample of this experiment. **Alt text:** Two bar charts of the amounts measured 30 min after each stimulus. JA is about 85 times higher after JA treatment than after wounding, whereas natural JA-Ile reaches similar amounts after the two treatments and is slightly lower after JA treatment.

Thus, the difference in the amount of natural JA-Ile present at 30 min after the two stimuli was small and not consistent in direction between the two experiments, whereas the loss of OsCOI2 alone reduced the transcript level reached after JA treatment to 15–52% of the wild-type level (Fig. 4) and had little or no effect after wounding (Fig. 3). The stimulus-dependent contribution of OsCOI2 is therefore unlikely to be explained by the amount of JA-Ile present.

### *OsJAZ10* expression 24 h after wounding shows the same trend

The experiments above examined the first 30 min after the stimulus. To ask whether the contribution of the two receptors changes at a later stage, we measured *OsJAZ10* expression 24 h after wounding (Fig. S4). *RERJ1* was not examined, because its transcript returns to the basal level within 2 h after wounding (Kiribuchi et al. 2005). The level reached in the double mutant was 32% of that in the wild type, close to the 22% observed 30 min after wounding, and neither single mutant differed appreciably from the wild type. In this single experiment, however, no comparison was significant after the Holm correction, although the groups differed overall (Welch’s ANOVA, *P* < 0.001; Table S2).

## Discussion

The *oscoi1b oscoi2* double mutant described here is, to our knowledge, the first rice line lacking OsCOI2 together with a member of the OsCOI1 clade. Such combinations had not been recovered from crosses between the single mutants (Inagaki et al. 2023), and a mutant lacking all three receptors has not been obtained because it is completely sterile (Wang et al. 2023). In both of the responses examined, the double mutant was affected far more than either single mutant. Thirty minutes after wounding, the transcript levels of *RERJ1* and *OsJAZ10* were 39% and 22% of the wild-type level in *oscoi1b oscoi2*, although neither single mutant differed significantly from the wild type; 30 min after JA treatment they were 5.2% and 9.8%, again lower than in either single mutant. The loss of one receptor is therefore compensated by the other — completely after wounding, and only in part after exogenous JA. Wang et al. (2023) cautioned against inferring functional redundancy from overlapping phenotypes alone, since such overlap may reflect the shallowness of the phenotyping; the present comparison addresses part of that concern, because the two receptors were tested against each other on a single quantitative output in one genetic background. The redundancy is nevertheless specific to this output: the double mutant was as sterile as *oscoi2* (8.2% and 4.6%; Fig. 1b), so fertility depends almost entirely on OsCOI2, and no further contribution from OsCOI1b was detected in its absence (Inagaki et al. 2023; Nguyen et al. 2023); *oscoi1b* alone showed only a small reduction (91.1% against 95.7%; *P* < 0.01; Fig. 1b).

The contribution of the two receptors depended on the stimulus. After JA treatment, OsCOI2 carried most of the response: its loss alone lowered the transcript levels to 15–52% of the wild-type level, and in one experiment *RERJ1* was not induced at all. This agrees with the dominant role of OsCOI2 in the transcriptional response of rice leaves to MeJA (Inagaki et al. 2023). What the double mutant adds is the origin of the response that survives in *oscoi2*: removing OsCOI1b as well lowered the levels to 5.2% and 9.8% of the wild type, so most of that remainder is mediated by OsCOI1b. A small induction of 2.3- to 3.0-fold nevertheless persisted, which the two receptors examined here do not account for. After wounding, by contrast, neither receptor was required on its own and both had to be removed before the response fell, so their contributions were comparable. The partial, rather than complete, loss of *OsJAZ* induction in the roots of *oscoi2* (Nguyen et al. 2023; Cheaib et al. 2024) points in the same direction.

Induction was not abolished in the double mutant: wounding still raised *RERJ1* and *OsJAZ10* transcript levels (818-fold and 12-fold), to 39% and 22% of the wild-type level. A residual induction of the same order is seen in *cpm2* (560-fold and 53-fold; 17% and 14% of the wild type; Fig. 2b, c), in which jasmonate biosynthesis is severely suppressed: before wounding it retains about one-tenth of the wild-type level of JA, which arises non-enzymatically from allene oxide, and 6% of that of JA-Ile, and wounding produces no detectable increase (Riemann et al. 2013). The residual response of the double mutant is therefore not unusual in size. In *Arabidopsis*, part of the wound-responsive transcriptome is induced independently of COI1 (Reymond et al. 2000). Wounding also provides inputs that an exogenous application of hormone does not: in *Arabidopsis*, wound-released glutamate triggers calcium waves through glutamate-receptor-like channels within seconds (Toyota et al. 2018). Either could contribute to the larger residual induction after wounding (818-fold and 12-fold) than after JA treatment (3.0-fold and 2.3-fold). Whether the residual response is mediated by OsCOI1a, by jasmonate-independent wound signaling, or by both cannot be decided from the present data. The stimulus dependence is not explained by the amount of JA-Ile present. Thirty minutes after the two treatments the wild type contained similar amounts of natural JA-Ile — differing by less than 1.4-fold, and in opposite directions in two independent experiments (Figs. 5 and S3) — although the JA-treated disks contained 85 times as much JA as the wounded segments (25.6 and 0.30 ng/mg FW). That figure is an upper bound, since the disks were not rinsed and the value includes applied JA carried over with the tissue; even so, the difference in the precursor was not carried through to the active conjugate, which has to be formed enzymatically within the cell. Non-natural JA-Ile, which can be formed from the racemic JA applied, amounted to at most 1.5% of the natural isomer and was often undetectable (Fig. S3c), too little to account for the difference. The small amount is consistent with the lower efficiency with which (+)-JA, rather than (−)-JA, is converted to its isoleucine conjugate in rice (Miyamoto et al. 2019). Nor was jasmonate accumulation impaired in the *oscoi1b*, *oscoi2*, and *oscoi1b oscoi2* mutants, which contained JA and natural JA-Ile within 17% of the wild-type amounts at 30 min after wounding (Fig. S2b). Because the analytical method did not resolve (+)-7-*iso*-JA-Ile from its C7 epimer, similar total amounts of natural JA-Ile do not necessarily imply similar amounts of the bioactive stereoisomer (Fonseca et al. 2009). Several factors could account for the stimulus dependence. Wounding generates jasmonate within the tissue and the induction is confined to the wounded region (Miyamoto et al. 2013), whereas exogenous JA reaches the cells uniformly from the medium, so the two stimuli may differ in the distribution of JA-Ile rather than in its amount. The receptors differ in the JAZ proteins they engage and in the ligand concentration they require — OsJAZ2 and OsJAZ5 interact specifically with OsCOI2, and the OsCOI2–OsJAZ2 interaction needed 0.1 µM (+)-7-*iso*-JA-Ile (Inagaki et al. 2023), and across the 45 co-receptor pairs the affinity for JA-Ile is higher, and the range of *OsJAZ* partners wider, for OsCOI2 than for OsCOI1a/1b (Okumura et al. 2023) — so a stimulus that induces a different JAZ repertoire could shift the balance between receptors. These spatial and biochemical differences may act together, with high local JA-Ile concentrations around a wound engaging the lower-affinity OsCOI1b as well, whereas hormone supplied uniformly from the medium would favor OsCOI2. Other jasmonate conjugates not measured here could also play a part, given that JA-Val and JA-Leu are bioactive in rice and are accepted best by OsCOI2 (Fu et al. 2022; Wang et al. 2023). These results sit somewhat apart from the current picture of the three rice receptors. OsCOI1b has been regarded as mainly developmental, governing root growth and seed size (Wang et al. 2023), and a synthetic agonist that binds OsCOI1a and OsCOI2 but not OsCOI1b enhances defense without the growth suppression attributed to the OsCOI1b–OsJAZ module (Xiao et al. 2025). The OsCOI1 clade is nonetheless functional in its own right: OsCOI1a and OsCOI1b act together to restrain inflorescence branching, and either gene restores the branching phenotype of the double mutant (Cao et al. 2026). That the same double mutant behaves like the wild type in the wound response examined here (Fig. 3a, b) therefore reflects the output measured rather than a lack of receptor function; the two studies differ in tissue and in the source of the hormone — developing inflorescences with endogenous jasmonate, against wounded leaf segments at 30 min. OsCOI2, conversely, has been cast as the stress-response receptor, and in the transcriptome obtained with a dual-mode molecular glue that activates OsCOI2 while blocking OsCOI1a/1b the classical jasmonate markers were not among the OsCOI2-dependent genes (Okumura et al. 2026). The present data show that OsCOI1b also supports the early stress-induced expression of two such markers, and does so most visibly when OsCOI2 is absent. However, two cautions apply to our results. First, marker induction is an output of the pathway and does not identify which COI–JAZ complex was formed, so these results should not be read as protein-interaction data. Second, the two markers are not fully independent: in a *rerj1* mutant the wound induction of *OsJAZ10* is reduced to 0.63–0.69 of the wild-type level between 0.5 and 2 h, a milder reduction than that of several other *OsJAZ* genes (Valea et al. 2022). Both are nevertheless early outputs downstream of COI–JAZ–MYC2 (Uji et al. 2016).

Our interpretation also has several limitations. Our conclusions pertain primarily to the first 30 min after stimulation; at 24 h after wounding, the pattern was similar in direction — *OsJAZ10* reached 32% of the wild-type level in the double mutant, close to the 22% at 30 min — although *oscoi2* alone was also lower (65%) and no comparison reached significance in this single experiment (Fig. S4), leaving open whether the balance between the two receptors shifts over time. Differences in experimental setup should also be noted, as wounding was applied to leaf segments whereas JA was supplied to leaf disks, so the two stimuli differed in tissue preparation as well as in the mode of delivery; likewise, the comparison with *cpm2* above draws on separate experiments, each normalized to its own wild type, and therefore reflects relative magnitude rather than a formal test. Genetically, moreover, *oscoi1a oscoi2* was not recovered, precluding an assessment of OsCOI1a in the absence of OsCOI2.

These findings point to several directions for future work. In chemical biology, receptor-selective agonists are being developed to uncouple defense from growth inhibition, exemplified by a dual-mode molecular glue that activates OsCOI2 while blocking OsCOI1a/1b (Okumura et al. 2026) and by 1-oxoindanoyl-isoleucine conjugates that act through OsCOI1a and OsCOI2, but not OsCOI1b, to enhance planthopper resistance without a yield penalty (Xiao et al. 2025). Our results suggest that OsCOI1b should not be overlooked in such designs, since it carries part of the early marker response and assumes a larger share when OsCOI2 is absent, implying that the output of a receptor-selective agonist may vary with both the stimulus and the time point examined. Clarifying the remaining contribution of OsCOI1a will in turn require strategies that bypass reproductive defects: because mutants lacking OsCOI2 are poorly fertile and a mutant lacking all three receptors is sterile (Wang et al. 2023), post-reproductive or spatially restricted depletion — such as inducible or tissue-specific genome editing, or RNA interference targeting all three receptors as proposed by Wang et al. (2023) — will be required. Shifting from bulk tissue to cellular resolution will be equally important. Because the jasmonate and transcript levels reported here are averages across whole leaf segments or disks, whereas wound-induced *RERJ1* expression is confined to the vicinity of the wound (Miyamoto et al. 2013), determining where JA-Ile accumulates, which cells respond, which JAZ partners each stimulus recruits, and how the COI and JAZ proteins themselves behave will require tissue– and cell-level analyses.

## Conclusion

The *oscoi1b oscoi2* double mutant shows that OsCOI1b and OsCOI2 act redundantly in the early induction of jasmonate-responsive genes, and that the weight of the two receptors depends on the stimulus: OsCOI2 carries most of the response to applied jasmonic acid, whereas after wounding either receptor suffices. The amount of JA-Ile formed does not account for this difference; where the hormone accumulates within the tissue, and which cells respond, remain to be determined.

## Supplementary material

Supplementary material is available at Bioscience, Biotechnology, and Biochemistry online.

## Data availability

The data underlying this article are available in Zenodo at https://doi.org/10.5281/zenodo.24854171.

## Author contribution

R.T. and C.E. performed the experiments. H.I. generated the mutant lines. E.Y. performed LC-MS/MS analysis. K.M. designed the study and wrote the manuscript. All authors read and approved the final manuscript.

## Funding

This work was supported by the Japan Society for the Promotion of Science (JSPS) KAKENHI under Grants JP25K18183 and JP18K14399; the Advanced Comprehensive Research Organization (ACRO) Research Grants of Teikyo University under Grant TeTe20-01; and the ACRO Incubation Grants of Teikyo University under Grant 25-137.

## Disclosure statement

No potential conflict of interest was reported by the authors.

## Acknowledgments

We thank Ms. Hisae Takahashi (former technical staff, Department of Biosciences, Teikyo University) for her assistance with plant cultivation and greenhouse management. During the preparation of this work, the authors used DeepL (DeepL SE; web service, accessed 2026) and PLaMo 3 Translate (Preferred Networks, Inc.; run locally with PLaMo Translate Desktop) to translate and revise the English text; Claude (Anthropic; Opus 5 and Opus 5.5) to draft and revise the English text, assist with literature searches, generate R code for statistical analyses, and check the consistency of statistical results; and Perplexity (Perplexity AI; web service, accessed 2026) to check the comprehensiveness of the literature search and to double-check the appropriateness of citations. After using these tools, the authors reviewed and edited the content, verified the cited sources and the analysis outputs, and take full responsibility for the content of the published article.

## Notes

https://doi.org/10.5281/zenodo.24854171

### Competing Interest Statement

The authors have declared no competing interest.

