## Supplementary materials for "Stimulus-dependent redundancy between jasmonoyl-L-isoleucine receptors, OsCOI1b and OsCOI2, in the early jasmonate response of rice"

**Table S1. Primers used in this study.**

| Primer name | Sequence (5′→3′) | Purpose |
| --- | --- | --- |
| *OsUBQ*-F | TCCGAGAGATGGGTTTCATC | RT-qPCR (104 bp) |
| *OsUBQ*-R | GCCAAGATTGCCAAGAAGAC | |
| *RERJ1*-F | ATTTTTGCGACACCCCACTA | RT-qPCR (155 bp) |
| *RERJ1*-R | GCTGGACCACCTTATTATTCATC | |
| *OsJAZ10*-F | GCGCAAGAGGATTGATTCAC | RT-qPCR (115 bp) |
| *OsJAZ10*-R | AAGGGGTTTCCCATCAATTC | |
| *OsCOI1b*-genotyping-F | CCACATGACCGAACTCACAG | Selection of the *oscoi1b oscoi2* double mutant: *Sac* I digestion and sequencing (503 bp) |
| *OsCOI1b*-genotyping-R | TGCAACAACCCCTAATCCTC | |
| *OsCOI1b*-genotyping-F2 | CATGACCGAACTCACAGTGG | Sequencing of the *oscoi1b* allele in the plants used in this study (331 bp) |
| *OsCOI1b*-genotyping-R2 | TTGGCAGTGATCTTCAGTGG | |
| *OsCOI2*-genotyping-F | CAACTTCCGCTTTTTCCTTG | Genotyping of the *oscoi2* allele by *Bsr* I digestion, and sequencing (500 bp) |
| *OsCOI2*-genotyping-R | CCTTGAGGAAGTGGAACGAG | |

**Table S2. Results of all statistical tests and the mean of every group. (a) Pairwise comparisons (Welch's t-test)**

| Figure | Panel | Experiment | Shown | Gene or compound | Comparison | n | Fold change or ratio | t | df | P | P (Holm) | Sig. |
|---|---|---|---|---|---|---|---|---|---|---|---|---|
| Fig. 1 | b | — | yes | — | WT vs *oscoi1b* | 6 | 0.952 | 4.42 | 9.00 | 0.002 | 0.003 | ** |
| Fig. 1 | b | — | yes | — | WT vs *oscoi2* | 6 | 0.048 | 10.9 | 5.01 | 1.1e-04 | 4.4e-04 | ** |
| Fig. 1 | b | — | yes | — | WT vs *oscoi1b oscoi2* | 6 | 0.086 | 10.4 | 5.01 | 1.4e-04 | 4.4e-04 | ** |
| Fig. 1 | b | — | yes | — | *oscoi2* vs *oscoi1b oscoi2* | 6 | 1.81 | -1.62 | 9.73 | 0.137 | 0.137 | ns |
| Fig. 2 | b | 240425 | yes | *RERJ1* | WT, 0 min vs WT, 30 min | 3 | 2,632 | -33.9 | 2.12 | 6.2e-04 | 0.001 | ** |
| Fig. 2 | b | 240425 | yes | *RERJ1* | *cpm2*, 0 min vs *cpm2*, 30 min | 3 | 560 | -26.9 | 3.68 | 2.3e-05 | 6.9e-05 | ** |
| Fig. 2 | b | 240425 | yes | *RERJ1* | WT, 30 min vs *cpm2*, 30 min | 3 | 0.169 | 12.2 | 2.32 | 0.004 | 0.004 | ** |
| Fig. 2 | b | 240508cpm2 | no | *RERJ1* | WT, 0 min vs WT, 30 min | 3 | 16.8 | -7.62 | 2.01 | 0.017 | 0.017 | * |
| Fig. 2 | b | 240508cpm2 | no | *RERJ1* | *cpm2*, 0 min vs *cpm2*, 30 min | 3 | 1,220 | -44.4 | 2.02 | 4.8e-04 | 9.5e-04 | ** |
| Fig. 2 | b | 240508cpm2 | no | *RERJ1* | WT, 30 min vs *cpm2*, 30 min | 3 | 0.288 | 62.7 | 3.53 | 1.7e-06 | 5.0e-06 | ** |
| Fig. 2 | c | 240425 | yes | *OsJAZ10* | WT, 0 min vs WT, 30 min | 3 | 57.7 | -24.5 | 3.80 | 2.6e-05 | 7.7e-05 | ** |
| Fig. 2 | c | 240425 | yes | *OsJAZ10* | *cpm2*, 0 min vs *cpm2*, 30 min | 3 | 53.4 | -30.8 | 3.25 | 4.1e-05 | 8.2e-05 | ** |
| Fig. 2 | c | 240425 | yes | *OsJAZ10* | WT, 30 min vs *cpm2*, 30 min | 3 | 0.139 | 11.5 | 3.91 | 3.7e-04 | 3.7e-04 | ** |
| Fig. 2 | c | 240508cpm2 | no | *OsJAZ10* | WT, 0 min vs WT, 30 min | 3 | 10.5 | -7.27 | 2.95 | 0.006 | 0.006 | ** |
| Fig. 2 | c | 240508cpm2 | no | *OsJAZ10* | *cpm2*, 0 min vs *cpm2*, 30 min | 3 | 56.9 | -18.3 | 2.87 | 4.6e-04 | 0.001 | ** |
| Fig. 2 | c | 240508cpm2 | no | *OsJAZ10* | WT, 30 min vs *cpm2*, 30 min | 3 | 0.095 | 13.6 | 3.46 | 4.0e-04 | 0.001 | ** |
| Fig. 2 | d | 240508jar1 | yes | *RERJ1* | WT, 0 min vs WT, 30 min | 3 | 438 | -17.3 | 2.00 | 0.003 | 0.007 | ** |
| Fig. 2 | d | 240508jar1 | yes | *RERJ1* | *osjar1*, 0 min vs *osjar1*, 30 min | 3 | 451 | -21.8 | 2.83 | 3.1e-04 | 9.2e-04 | ** |
| Fig. 2 | d | 240508jar1 | yes | *RERJ1* | WT, 30 min vs *osjar1*, 30 min | 3 | 0.202 | 6.29 | 2.01 | 0.024 | 0.024 | * |
| Fig. 2 | d | 240530 | no | *RERJ1* | WT, 0 min vs WT, 30 min | 3 | 1,237 | -6.55 | 2.00 | 0.023 | 0.023 | * |
| Fig. 2 | d | 240530 | no | *RERJ1* | *osjar1*, 0 min vs *osjar1*, 30 min | 3 | 602 | -28.4 | 2.12 | 9.1e-04 | 0.002 | ** |
| Fig. 2 | d | 240530 | no | *RERJ1* | WT, 30 min vs *osjar1*, 30 min | 3 | 0.173 | 43.3 | 2.61 | 8.4e-05 | 2.5e-04 | ** |
| Fig. 2 | e | 240508jar1 | yes | *OsJAZ10* | WT, 0 min vs WT, 30 min | 3 | 19.7 | -8.88 | 2.21 | 0.009 | 0.018 | * |
| Fig. 2 | e | 240508jar1 | yes | *OsJAZ10* | *osjar1*, 0 min vs *osjar1*, 30 min | 3 | 13.0 | -7.04 | 3.38 | 0.004 | 0.012 | * |
| Fig. 2 | e | 240508jar1 | yes | *OsJAZ10* | WT, 30 min vs *osjar1*, 30 min | 3 | 0.197 | 5.13 | 2.23 | 0.028 | 0.028 | * |
| Fig. 2 | e | 240530 | no | *OsJAZ10* | WT, 0 min vs WT, 30 min | 3 | 32.1 | -45.0 | 2.20 | 2.7e-04 | 2.7e-04 | ** |
| Fig. 2 | e | 240530 | no | *OsJAZ10* | *osjar1*, 0 min vs *osjar1*, 30 min | 3 | 9.96 | -31.0 | 3.52 | 2.0e-05 | 6.1e-05 | ** |
| Fig. 2 | e | 240530 | no | *OsJAZ10* | WT, 30 min vs *osjar1*, 30 min | 3 | 0.153 | 41.9 | 2.63 | 8.7e-05 | 1.7e-04 | ** |
| Fig. 3 | a | 240607 | yes | *RERJ1* | WT, 0 min vs WT, 30 min | 3 | 160 | -24.2 | 2.27 | 8.7e-04 | 0.004 | ** |
| Fig. 3 | a | 240607 | yes | *RERJ1* | *oscoi1a oscoi1b*, 0 min vs *oscoi1a oscoi1b*, 30 min | 3 | 836 | -27.8 | 2.14 | 9.0e-04 | 0.004 | ** |
| Fig. 3 | a | 240607 | yes | *RERJ1* | *oscoi2*, 0 min vs *oscoi2*, 30 min | 3 | 841 | -26.0 | 2.16 | 9.7e-04 | 0.004 | ** |
| Fig. 3 | a | 240607 | yes | *RERJ1* | WT, 30 min vs *oscoi1a oscoi1b*, 30 min | 3 | 1.08 | -1.18 | 3.88 | 0.306 | 0.306 | ns |
| Fig. 3 | a | 240607 | yes | *RERJ1* | WT, 30 min vs *oscoi2*, 30 min | 3 | 0.798 | 3.07 | 4.00 | 0.037 | 0.075 | ns |
| Fig. 3 | b | 240607 | yes | *OsJAZ10* | WT, 0 min vs WT, 30 min | 3 | 18.0 | -20.0 | 2.78 | 4.4e-04 | 0.002 | ** |
| Fig. 3 | b | 240607 | yes | *OsJAZ10* | *oscoi1a oscoi1b*, 0 min vs *oscoi1a oscoi1b*, 30 min | 3 | 47.9 | -23.8 | 2.27 | 9.0e-04 | 0.003 | ** |
| Fig. 3 | b | 240607 | yes | *OsJAZ10* | *oscoi2*, 0 min vs *oscoi2*, 30 min | 3 | 16.8 | -38.9 | 2.62 | 1.1e-04 | 5.4e-04 | ** |
| Fig. 3 | b | 240607 | yes | *OsJAZ10* | WT, 30 min vs *oscoi1a oscoi1b*, 30 min | 3 | 1.05 | -0.710 | 3.54 | 0.522 | 0.522 | ns |
| Fig. 3 | b | 240607 | yes | *OsJAZ10* | WT, 30 min vs *oscoi2*, 30 min | 3 | 0.689 | 4.14 | 3.94 | 0.015 | 0.030 | * |
| Fig. 3 | c | 240604 | yes | *RERJ1* | WT, 0 min vs WT, 30 min | 3 | 2,501 | -15.4 | 2.01 | 0.004 | 0.021 | * |
| Fig. 3 | c | 240604 | yes | *RERJ1* | *oscoi1b*, 0 min vs *oscoi1b*, 30 min | 3 | 1,101 | -14.5 | 2.31 | 0.003 | 0.018 | * |
| Fig. 3 | c | 240604 | yes | *RERJ1* | *oscoi2*, 0 min vs *oscoi2*, 30 min | 3 | 1,675 | -41.2 | 2.38 | 1.9e-04 | 0.002 | ** |
| Fig. 3 | c | 240604 | yes | *RERJ1* | *oscoi1b oscoi2*, 0 min vs *oscoi1b oscoi2*, 30 min | 3 | 818 | -8.53 | 2.04 | 0.013 | 0.038 | * |
| Fig. 3 | c | 240604 | yes | *RERJ1* | WT, 30 min vs *oscoi1b*, 30 min | 3 | 1.35 | -2.28 | 2.09 | 0.145 | 0.145 | ns |
| Fig. 3 | c | 240604 | yes | *RERJ1* | WT, 30 min vs *oscoi2*, 30 min | 3 | 1.20 | -3.23 | 2.52 | 0.061 | 0.123 | ns |
| Fig. 3 | c | 240604 | yes | *RERJ1* | WT, 30 min vs *oscoi1b oscoi2*, 30 min | 3 | 0.394 | 11.7 | 2.25 | 0.005 | 0.021 | * |
| Fig. 3 | c | 240604 | yes | *RERJ1* | *oscoi1b*, 30 min vs *oscoi1b oscoi2*, 30 min | 3 | 0.292 | 8.14 | 3.26 | 0.003 | 0.018 | * |
| Fig. 3 | c | 240604 | yes | *RERJ1* | *oscoi2*, 30 min vs *oscoi1b oscoi2*, 30 min | 3 | 0.328 | 11.9 | 3.55 | 5.6e-04 | 0.004 | ** |
| Fig. 3 | d | 240604 | yes | *OsJAZ10* | WT, 0 min vs WT, 30 min | 3 | 63.9 | -37.9 | 3.92 | 3.6e-06 | 3.2e-05 | ** |

| Figure | Panel | Experiment | Shown | Gene or compound | Comparison | n | Fold change or ratio | t | df | P | P (Holm) | Sig. |
|---|---|---|---|---|---|---|---|---|---|---|---|---|
| Fig. 3 | d | 240604 | yes | *OsJAZ10* | *oscoi1b*, 0 min vs *oscoi1b*, 30 min | 3 | 36.9 | -12.4 | 2.21 | 0.004 | 0.027 | * |
| Fig. 3 | d | 240604 | yes | *OsJAZ10* | *oscoi2*, 0 min vs *oscoi2*, 30 min | 3 | 41.2 | -31.1 | 3.55 | 1.9e-05 | 1.5e-04 | ** |
| Fig. 3 | d | 240604 | yes | *OsJAZ10* | *oscoi1b oscoi2*, 0 min vs *oscoi1b oscoi2*, 30 min | 3 | 11.9 | -12.2 | 2.31 | 0.004 | 0.027 | * |
| Fig. 3 | d | 240604 | yes | *OsJAZ10* | WT, 30 min vs *oscoi1b*, 30 min | 3 | 1.08 | -0.779 | 3.96 | 0.480 | 0.645 | ns |
| Fig. 3 | d | 240604 | yes | *OsJAZ10* | WT, 30 min vs *oscoi2*, 30 min | 3 | 0.895 | 1.13 | 3.99 | 0.323 | 0.645 | ns |
| Fig. 3 | d | 240604 | yes | *OsJAZ10* | WT, 30 min vs *oscoi1b oscoi2*, 30 min | 3 | 0.220 | 7.24 | 2.52 | 0.0095 | 0.046 | * |
| Fig. 3 | d | 240604 | yes | *OsJAZ10* | *oscoi1b*, 30 min vs *oscoi1b oscoi2*, 30 min | 3 | 0.204 | 7.68 | 2.43 | 0.009 | 0.046 | * |
| Fig. 3 | d | 240604 | yes | *OsJAZ10* | *oscoi2*, 30 min vs *oscoi1b oscoi2*, 30 min | 3 | 0.246 | 6.75 | 2.47 | 0.012 | 0.046 | * |
| Fig. 4 | a | 240628 | yes | *RERJ1* | WT, mock vs WT, JA | 3 | 5.85 | -14.4 | 3.13 | 5.7e-04 | 0.002 | ** |
| Fig. 4 | a | 240628 | yes | *RERJ1* | *oscoi1a oscoi1b*, mock vs *oscoi1a oscoi1b*, JA | 3 | 5.01 | -10.4 | 2.80 | 0.003 | 0.008 | ** |
| Fig. 4 | a | 240628 | yes | *RERJ1* | *oscoi2*, mock vs *oscoi2*, JA | 3 | 0.962 | 0.265 | 3.78 | 0.805 | 1.000 | ns |
| Fig. 4 | a | 240628 | yes | *RERJ1* | WT, JA vs *oscoi1a oscoi1b*, JA | 3 | 0.917 | 0.488 | 3.73 | 0.653 | 1.000 | ns |
| Fig. 4 | a | 240628 | yes | *RERJ1* | WT, JA vs *oscoi2*, JA | 3 | 0.150 | 12.0 | 3.97 | 2.9e-04 | 0.001 | ** |
| Fig. 4 | b | 240628 | yes | *OsJAZ10* | WT, mock vs WT, JA | 3 | 5.28 | -17.0 | 2.41 | 0.001 | 0.006 | ** |
| Fig. 4 | b | 240628 | yes | *OsJAZ10* | *oscoi1a oscoi1b*, mock vs *oscoi1a oscoi1b*, JA | 3 | 7.17 | -11.5 | 2.15 | 0.006 | 0.017 | * |
| Fig. 4 | b | 240628 | yes | *OsJAZ10* | *oscoi2*, mock vs *oscoi2*, JA | 3 | 1.89 | -4.81 | 3.04 | 0.017 | 0.033 | * |
| Fig. 4 | b | 240628 | yes | *OsJAZ10* | WT, JA vs *oscoi1a oscoi1b*, JA | 3 | 0.856 | 1.59 | 2.47 | 0.230 | 0.230 | ns |
| Fig. 4 | b | 240628 | yes | *OsJAZ10* | WT, JA vs *oscoi2*, JA | 3 | 0.239 | 9.59 | 3.81 | 8.3e-04 | 0.004 | ** |
| Fig. 4 | c | 240709 | yes | *RERJ1* | WT, mock vs WT, JA | 3 | 5.79 | -4.38 | 2.15 | 0.042 | 0.169 | ns |
| Fig. 4 | c | 240709 | yes | *RERJ1* | *oscoi1b*, mock vs *oscoi1b*, JA | 3 | 7.45 | -4.71 | 2.51 | 0.027 | 0.134 | ns |
| Fig. 4 | c | 240709 | yes | *RERJ1* | *oscoi2*, mock vs *oscoi2*, JA | 3 | 4.16 | -2.10 | 2.85 | 0.132 | 0.395 | ns |
| Fig. 4 | c | 240709 | yes | *RERJ1* | *oscoi1b oscoi2*, mock vs *oscoi1b oscoi2*, JA | 3 | 3.02 | -9.12 | 2.95 | 0.003 | 0.021 | * |
| Fig. 4 | c | 240709 | yes | *RERJ1* | WT, JA vs *oscoi1b*, JA | 3 | 1.08 | -0.499 | 3.05 | 0.651 | 0.651 | ns |
| Fig. 4 | c | 240709 | yes | *RERJ1* | WT, JA vs *oscoi2*, JA | 3 | 0.519 | 2.18 | 2.28 | 0.145 | 0.395 | ns |
| Fig. 4 | c | 240709 | yes | *RERJ1* | WT, JA vs *oscoi1b oscoi2*, JA | 3 | 0.052 | 31.3 | 3.61 | 1.6e-05 | 1.4e-04 | ** |
| Fig. 4 | c | 240709 | yes | *RERJ1* | *oscoi1b*, JA vs *oscoi1b oscoi2*, JA | 3 | 0.048 | 19.7 | 2.56 | 7.2e-04 | 0.006 | ** |
| Fig. 4 | c | 240709 | yes | *RERJ1* | *oscoi2*, JA vs *oscoi1b oscoi2*, JA | 3 | 0.101 | 7.76 | 2.14 | 0.013 | 0.080 | ns |
| Fig. 4 | d | 240709 | yes | *OsJAZ10* | WT, mock vs WT, JA | 3 | 9.12 | -5.75 | 2.35 | 0.020 | 0.060 | ns |
| Fig. 4 | d | 240709 | yes | *OsJAZ10* | *oscoi1b*, mock vs *oscoi1b*, JA | 3 | 9.16 | -7.05 | 2.34 | 0.013 | 0.051 | ns |
| Fig. 4 | d | 240709 | yes | *OsJAZ10* | *oscoi2*, mock vs *oscoi2*, JA | 3 | 4.96 | -4.04 | 2.22 | 0.047 | 0.094 | ns |
| Fig. 4 | d | 240709 | yes | *OsJAZ10* | *oscoi1b oscoi2*, mock vs *oscoi1b oscoi2*, JA | 3 | 2.34 | -8.45 | 4.00 | 0.001 | 0.006 | ** |
| Fig. 4 | d | 240709 | yes | *OsJAZ10* | WT, JA vs *oscoi1b*, JA | 3 | 0.934 | 0.492 | 3.83 | 0.650 | 0.650 | ns |
| Fig. 4 | d | 240709 | yes | *OsJAZ10* | WT, JA vs *oscoi2*, JA | 3 | 0.438 | 5.84 | 3.87 | 0.005 | 0.024 | * |
| Fig. 4 | d | 240709 | yes | *OsJAZ10* | WT, JA vs *oscoi1b oscoi2*, JA | 3 | 0.098 | 18.0 | 3.43 | 1.6e-04 | 0.001 | ** |
| Fig. 4 | d | 240709 | yes | *OsJAZ10* | *oscoi1b*, JA vs *oscoi1b oscoi2*, JA | 3 | 0.104 | 20.0 | 3.82 | 5.2e-05 | 4.7e-04 | ** |
| Fig. 4 | d | 240709 | yes | *OsJAZ10* | *oscoi2*, JA vs *oscoi1b oscoi2*, JA | 3 | 0.223 | 13.1 | 3.78 | 2.7e-04 | 0.002 | ** |
| Fig. 5 | | 241113 | no | JA-Ile_non-natural | wounding vs JA | 3 | | | | not tested | | not tested |
| Fig. 5 | a | 241113 | yes | JA | wounding vs JA | 3 | 84.6 | -14.6 | 2.00 | 0.005 | 0.009 | ** |
| Fig. 5 | b | 241113 | yes | JA-Ile_natural | wounding vs JA | 3 | 0.742 | 3.96 | 3.97 | 0.017 | 0.017 | * |
| Fig. S1 | a | 240419 | yes | *RERJ1* | WT, 0 min vs WT, 30 min | 3 | 671 | -43.2 | 3.62 | 4.8e-06 | 1.9e-05 | ** |
| Fig. S1 | a | 240419 | yes | *RERJ1* | *oscoi1a oscoi1b*, 0 min vs *oscoi1a oscoi1b*, 30 min | 3 | 894 | -63.8 | 3.81 | 6.6e-07 | 3.3e-06 | ** |
| Fig. S1 | a | 240419 | yes | *RERJ1* | *oscoi2*, 0 min vs *oscoi2*, 30 min | 3 | 516 | -49.6 | 2.91 | 2.3e-05 | 7.0e-05 | ** |
| Fig. S1 | a | 240419 | yes | *RERJ1* | WT, 30 min vs *oscoi1a oscoi1b*, 30 min | 3 | 0.834 | 1.50 | 3.99 | 0.208 | 0.208 | ns |
| Fig. S1 | a | 240419 | yes | *RERJ1* | WT, 30 min vs *oscoi2*, 30 min | 3 | 1.41 | -3.30 | 3.39 | 0.038 | 0.077 | ns |
| Fig. S1 | b | 240419 | yes | *OsJAZ10* | WT, 0 min vs WT, 30 min | 3 | 42.6 | -68.6 | 2.93 | 8.7e-06 | 4.3e-05 | ** |
| Fig. S1 | b | 240419 | yes | *OsJAZ10* | *oscoi1a oscoi1b*, 0 min vs *oscoi1a oscoi1b*, 30 min | 3 | 44.1 | -14.9 | 2.69 | 0.001 | 0.003 | ** |
| Fig. S1 | b | 240419 | yes | *OsJAZ10* | *oscoi2*, 0 min vs *oscoi2*, 30 min | 3 | 21.4 | -17.8 | 3.14 | 2.9e-04 | 0.001 | ** |
| Fig. S1 | b | 240419 | yes | *OsJAZ10* | WT, 30 min vs *oscoi1a oscoi1b*, 30 min | 3 | 0.909 | 0.857 | 2.92 | 0.456 | 0.456 | ns |
| Fig. S1 | b | 240419 | yes | *OsJAZ10* | WT, 30 min vs *oscoi2*, 30 min | 3 | 0.702 | 3.64 | 3.22 | 0.032 | 0.064 | ns |
| Fig. S1 | c | 240820 | yes | *RERJ1* | WT, 0 min vs WT, 30 min | 3 | 10,139 | -125 | 2.62 | 5.1e-06 | 4.6e-05 | ** |

| Figure | Panel | Experiment | Shown | Gene or compound | Comparison | n | Fold change or ratio | t | df | P | P (Holm) | Sig. |
|---|---|---|---|---|---|---|---|---|---|---|---|---|
| Fig. S1 | c | 240820 | yes | *RERJ1* | *oscoi1b*, 0 min vs *oscoi1b*, 30 min | 3 | 11,247 | -20.4 | 2.06 | 0.002 | 0.015 | * |
| Fig. S1 | c | 240820 | yes | *RERJ1* | *oscoi2*, 0 min vs *oscoi2*, 30 min | 3 | 10,112 | -14.3 | 2.24 | 0.003 | 0.018 | * |
| Fig. S1 | c | 240820 | yes | *RERJ1* | *oscoi1b oscoi2*, 0 min vs *oscoi1b oscoi2*, 30 min | 3 | 10,212 | -37.4 | 2.15 | 4.6e-04 | 0.004 | ** |
| Fig. S1 | c | 240820 | yes | *RERJ1* | WT, 30 min vs *oscoi1b*, 30 min | 3 | 0.835 | 2.03 | 3.85 | 0.115 | 0.252 | ns |
| Fig. S1 | c | 240820 | yes | *RERJ1* | WT, 30 min vs *oscoi2*, 30 min | 3 | 0.957 | 0.263 | 2.76 | 0.811 | 0.811 | ns |
| Fig. S1 | c | 240820 | yes | *RERJ1* | WT, 30 min vs *oscoi1b oscoi2*, 30 min | 3 | 0.600 | 6.15 | 3.52 | 0.005 | 0.027 | * |
| Fig. S1 | c | 240820 | yes | *RERJ1* | *oscoi1b*, 30 min vs *oscoi1b oscoi2*, 30 min | 3 | 0.719 | 4.52 | 3.87 | 0.011 | 0.046 | * |
| Fig. S1 | c | 240820 | yes | *RERJ1* | *oscoi2*, 30 min vs *oscoi1b oscoi2*, 30 min | 3 | 0.628 | 2.89 | 2.36 | 0.084 | 0.252 | ns |
| Fig. S1 | d | 240820 | yes | *OsJAZ10* | WT, 0 min vs WT, 30 min | 3 | 104 | -64.4 | 2.27 | 9.4e-05 | 6.6e-04 | ** |
| Fig. S1 | d | 240820 | yes | *OsJAZ10* | *oscoi1b*, 0 min vs *oscoi1b*, 30 min | 3 | 133 | -35.7 | 2.00 | 7.8e-04 | 0.004 | ** |
| Fig. S1 | d | 240820 | yes | *OsJAZ10* | *oscoi2*, 0 min vs *oscoi2*, 30 min | 3 | 67.9 | -20.4 | 4.00 | 3.4e-05 | 2.7e-04 | ** |
| Fig. S1 | d | 240820 | yes | *OsJAZ10* | *oscoi1b oscoi2*, 0 min vs *oscoi1b oscoi2*, 30 min | 3 | 33.0 | -66.9 | 2.83 | 1.3e-05 | 1.2e-04 | ** |
| Fig. S1 | d | 240820 | yes | *OsJAZ10* | WT, 30 min vs *oscoi1b*, 30 min | 3 | 0.817 | 2.89 | 2.00 | 0.102 | 0.203 | ns |
| Fig. S1 | d | 240820 | yes | *OsJAZ10* | WT, 30 min vs *oscoi2*, 30 min | 3 | 0.730 | 1.95 | 2.88 | 0.150 | 0.203 | ns |
| Fig. S1 | d | 240820 | yes | *OsJAZ10* | WT, 30 min vs *oscoi1b oscoi2*, 30 min | 3 | 0.318 | 13.6 | 3.52 | 3.6e-04 | 0.002 | ** |
| Fig. S1 | d | 240820 | yes | *OsJAZ10* | *oscoi1b*, 30 min vs *oscoi1b oscoi2*, 30 min | 3 | 0.389 | 19.9 | 2.01 | 0.002 | 0.0099 | ** |
| Fig. S1 | d | 240820 | yes | *OsJAZ10* | *oscoi2*, 30 min vs *oscoi1b oscoi2*, 30 min | 3 | 0.436 | 5.44 | 2.42 | 0.021 | 0.062 | ns |
| Fig. S1 | e | 240716 | yes | *RERJ1* | WT, mock vs WT, JA | 3 | 3.12 | -11.1 | 2.63 | 0.003 | 0.014 | * |
| Fig. S1 | e | 240716 | yes | *RERJ1* | *oscoi1a oscoi1b*, mock vs *oscoi1a oscoi1b*, JA | 3 | 14.4 | -10.3 | 2.36 | 0.005 | 0.021 | * |
| Fig. S1 | e | 240716 | yes | *RERJ1* | *oscoi2*, mock vs *oscoi2*, JA | 3 | 6.03 | -3.20 | 2.32 | 0.070 | 0.211 | ns |
| Fig. S1 | e | 240716 | yes | *RERJ1* | WT, JA vs *oscoi1a oscoi1b*, JA | 3 | 1.25 | -2.66 | 2.98 | 0.077 | 0.211 | ns |
| Fig. S1 | e | 240716 | yes | *RERJ1* | WT, JA vs *oscoi2*, JA | 3 | 0.376 | 1.80 | 2.02 | 0.212 | 0.212 | ns |
| Fig. S1 | f | 240716 | yes | *OsJAZ10* | WT, mock vs WT, JA | 3 | 3.01 | -4.47 | 3.99 | 0.011 | 0.045 | * |
| Fig. S1 | f | 240716 | yes | *OsJAZ10* | *oscoi1a oscoi1b*, mock vs *oscoi1a oscoi1b*, JA | 3 | 15.4 | -29.9 | 3.15 | 5.6e-05 | 2.8e-04 | ** |
| Fig. S1 | f | 240716 | yes | *OsJAZ10* | *oscoi2*, mock vs *oscoi2*, JA | 3 | 5.18 | -4.97 | 2.79 | 0.019 | 0.056 | ns |
| Fig. S1 | f | 240716 | yes | *OsJAZ10* | WT, JA vs *oscoi1a oscoi1b*, JA | 3 | 1.16 | -0.779 | 2.85 | 0.496 | 0.496 | ns |
| Fig. S1 | f | 240716 | yes | *OsJAZ10* | WT, JA vs *oscoi2*, JA | 3 | 0.433 | 2.42 | 3.15 | 0.090 | 0.180 | ns |
| Fig. S1 | g | 240726 | yes | *RERJ1* | WT, mock vs WT, JA | 3 | 3.37 | -10.3 | 3.42 | 0.001 | 0.005 | ** |
| Fig. S1 | g | 240726 | yes | *RERJ1* | *oscoi1b*, mock vs *oscoi1b*, JA | 3 | 10.2 | -13.0 | 3.97 | 2.1e-04 | 0.001 | ** |
| Fig. S1 | g | 240726 | yes | *RERJ1* | *oscoi2*, mock vs *oscoi2*, JA | 3 | 2.66 | -2.36 | 2.33 | 0.124 | 0.372 | ns |
| Fig. S1 | g | 240726 | yes | *RERJ1* | *oscoi1b oscoi2*, mock vs *oscoi1b oscoi2*, JA | 3 | 2.92 | -1.53 | 2.22 | 0.254 | 0.508 | ns |
| Fig. S1 | g | 240726 | yes | *RERJ1* | WT, JA vs *oscoi1b*, JA | 3 | 0.990 | 0.059 | 3.71 | 0.956 | 0.956 | ns |
| Fig. S1 | g | 240726 | yes | *RERJ1* | WT, JA vs *oscoi2*, JA | 3 | 0.158 | 12.2 | 3.91 | 3.0e-04 | 0.002 | ** |
| Fig. S1 | g | 240726 | yes | *RERJ1* | WT, JA vs *oscoi1b oscoi2*, JA | 3 | 0.033 | 18.2 | 3.35 | 1.8e-04 | 0.001 | ** |
| Fig. S1 | g | 240726 | yes | *RERJ1* | *oscoi1b*, JA vs *oscoi1b oscoi2*, JA | 3 | 0.033 | 16.5 | 3.87 | 1.0e-04 | 9.0e-04 | ** |
| Fig. S1 | g | 240726 | yes | *RERJ1* | *oscoi2*, JA vs *oscoi1b oscoi2*, JA | 3 | 0.209 | 7.96 | 3.65 | 0.002 | 0.008 | ** |
| Fig. S1 | h | 240726 | yes | *OsJAZ10* | WT, mock vs WT, JA | 3 | 5.58 | -8.37 | 3.99 | 0.001 | 0.006 | ** |
| Fig. S1 | h | 240726 | yes | *OsJAZ10* | *oscoi1b*, mock vs *oscoi1b*, JA | 3 | 13.0 | -10.3 | 4.00 | 5.0e-04 | 0.004 | ** |
| Fig. S1 | h | 240726 | yes | *OsJAZ10* | *oscoi2*, mock vs *oscoi2*, JA | 3 | 5.91 | -12.7 | 3.09 | 9.1e-04 | 0.005 | ** |
| Fig. S1 | h | 240726 | yes | *OsJAZ10* | *oscoi1b oscoi2*, mock vs *oscoi1b oscoi2*, JA | 3 | 2.45 | -3.59 | 3.41 | 0.030 | 0.060 | ns |
| Fig. S1 | h | 240726 | yes | *OsJAZ10* | WT, JA vs *oscoi1b*, JA | 3 | 0.917 | 0.381 | 3.91 | 0.723 | 0.723 | ns |
| Fig. S1 | h | 240726 | yes | *OsJAZ10* | WT, JA vs *oscoi2*, JA | 3 | 0.294 | 7.55 | 2.78 | 0.006 | 0.019 | * |
| Fig. S1 | h | 240726 | yes | *OsJAZ10* | WT, JA vs *oscoi1b oscoi2*, JA | 3 | 0.054 | 14.6 | 3.97 | 1.4e-04 | 0.001 | ** |
| Fig. S1 | h | 240726 | yes | *OsJAZ10* | *oscoi1b*, JA vs *oscoi1b oscoi2*, JA | 3 | 0.059 | 12.9 | 3.78 | 2.9e-04 | 0.002 | ** |
| Fig. S1 | h | 240726 | yes | *OsJAZ10* | *oscoi2*, JA vs *oscoi1b oscoi2*, JA | 3 | 0.183 | 11.3 | 2.92 | 0.002 | 0.007 | ** |
| Fig. S2 | a | 240105 | yes | JA | WT, 30 min vs *oscoi1a oscoi1b*, 30 min | 3 | 0.552 | 5.42 | 4.00 | 0.006 | 0.023 | * |
| Fig. S2 | a | 240105 | yes | JA | WT, 30 min vs *oscoi2*, 30 min | 3 | 0.951 | 0.426 | 3.22 | 0.697 | 0.697 | ns |
| Fig. S2 | a | 240105 | yes | JA-Ile_natural | WT, 30 min vs *oscoi1a oscoi1b*, 30 min | 3 | 0.669 | 2.81 | 3.46 | 0.057 | 0.171 | ns |
| Fig. S2 | a | 240105 | yes | JA-Ile_natural | WT, 30 min vs *oscoi2*, 30 min | 3 | 1.33 | -1.95 | 2.68 | 0.157 | 0.314 | ns |
| Fig. S2 | a | 240116 | no | JA | WT, 30 min vs *oscoi1a oscoi1b*, 30 min | 3 | 2.90 | -3.12 | 2.32 | 0.073 | 0.220 | ns |

| Figure | Panel | Experiment | Shown | Gene or compound | Comparison | n | Fold change or ratio | t | df | P | P (Holm) | Sig. |
|---|---|---|---|---|---|---|---|---|---|---|---|---|
| Fig. S2 | a | 240116 | no | JA | WT, 30 min vs *oscoi2*, 30 min | 3 | 2.79 | -2.94 | 2.32 | 0.082 | 0.220 | ns |
| Fig. S2 | a | 240116 | no | JA-Ile_natural | WT, 30 min vs *oscoi1a oscoi1b*, 30 min | 3 | 3.29 | -2.56 | 2.22 | 0.113 | 0.220 | ns |
| Fig. S2 | a | 240116 | no | JA-Ile_natural | WT, 30 min vs *oscoi2*, 30 min | 3 | 4.26 | -4.22 | 2.31 | 0.040 | 0.161 | ns |
| Fig. S2 | b | 240620 | yes | JA | WT, 30 min vs *oscoi1b*, 30 min | 3 | 1.11 | -1.08 | 2.09 | 0.390 | 1.000 | ns |
| Fig. S2 | b | 240620 | yes | JA | WT, 30 min vs *oscoi2*, 30 min | 3 | 1.10 | -2.80 | 2.90 | 0.071 | 0.426 | ns |
| Fig. S2 | b | 240620 | yes | JA | WT, 30 min vs *oscoi1b oscoi2*, 30 min | 3 | 0.927 | 1.56 | 2.48 | 0.236 | 0.943 | ns |
| Fig. S2 | b | 240620 | yes | JA-Ile_natural | WT, 30 min vs *oscoi1b*, 30 min | 3 | 1.04 | -0.329 | 3.34 | 0.762 | 1.000 | ns |
| Fig. S2 | b | 240620 | yes | JA-Ile_natural | WT, 30 min vs *oscoi2*, 30 min | 3 | 1.17 | -1.74 | 4.00 | 0.157 | 0.785 | ns |
| Fig. S2 | b | 240620 | yes | JA-Ile_natural | WT, 30 min vs *oscoi1b oscoi2*, 30 min | 3 | 1.02 | -0.190 | 3.87 | 0.859 | 1.000 | ns |
| Fig. S3 | a | 241119 | yes | JA | wounding vs JA | 3 | 68.4 | -7.16 | 2.00 | 0.019 | 0.038 | * |
| Fig. S3 | b | 241119 | yes | JA-Ile_natural | wounding vs JA | 3 | 1.18 | -0.801 | 2.04 | 0.506 | 0.506 | ns |
| Fig. S3 | c | 241119 | yes | JA-Ile_non-natural | wounding vs JA | 3 | | | | not tested | | not tested |
| Fig. S4 | | 250718 | yes | *OsJAZ10* | WT, 0 h vs WT, 24 h | 3 | 3.79 | -4.68 | 3.65 | 0.012 | 0.082 | ns |
| Fig. S4 | | 250718 | yes | *OsJAZ10* | *oscoi1b*, 0 h vs *oscoi1b*, 24 h | 3 | 3.80 | -6.35 | 2.17 | 0.019 | 0.114 | ns |
| Fig. S4 | | 250718 | yes | *OsJAZ10* | *oscoi2*, 0 h vs *oscoi2*, 24 h | 3 | 2.98 | -5.57 | 3.60 | 0.007 | 0.062 | ns |
| Fig. S4 | | 250718 | yes | *OsJAZ10* | *oscoi1b oscoi2*, 0 h vs *oscoi1b oscoi2*, 24 h | 3 | 1.42 | -1.88 | 3.83 | 0.137 | 0.411 | ns |
| Fig. S4 | | 250718 | yes | *OsJAZ10* | WT, 24 h vs *oscoi1b*, 24 h | 3 | 0.792 | 1.35 | 2.26 | 0.296 | 0.411 | ns |
| Fig. S4 | | 250718 | yes | *OsJAZ10* | WT, 24 h vs *oscoi2*, 24 h | 3 | 0.652 | 1.85 | 3.99 | 0.139 | 0.411 | ns |
| Fig. S4 | | 250718 | yes | *OsJAZ10* | WT, 24 h vs *oscoi1b oscoi2*, 24 h | 3 | 0.324 | 5.07 | 3.93 | 0.007 | 0.062 | ns |
| Fig. S4 | | 250718 | yes | *OsJAZ10* | *oscoi1b*, 24 h vs *oscoi1b oscoi2*, 24 h | 3 | 0.410 | 5.88 | 2.34 | 0.019 | 0.114 | ns |
| Fig. S4 | | 250718 | yes | *OsJAZ10* | *oscoi2*, 24 h vs *oscoi1b oscoi2*, 24 h | 3 | 0.497 | 3.23 | 3.97 | 0.032 | 0.129 | ns |

**Table S2 (b) Overall difference among the groups of a panel (Welch's ANOVA)**

| Figure | Panel | Experiment | Gene | F | df1 | df2 | P |
|---|---|---|---|---|---|---|---|
| Fig. 1 | b | — | — | 71.1 | 3 | 9.79 | 6.0e-07 |
| Fig. 2 | b | 240425 | *RERJ1* | 702 | 3 | 3.63 | 1.8e-05 |
| Fig. 2 | b | 240508cpm2 | *RERJ1* | 1,529 | 3 | 3.90 | 1.9e-06 |
| Fig. 2 | c | 240425 | *OsJAZ10* | 546 | 3 | 4.28 | 5.6e-06 |
| Fig. 2 | c | 240508cpm2 | *OsJAZ10* | 171 | 3 | 4.17 | 8.3e-05 |
| Fig. 2 | d | 240508jar1 | *RERJ1* | 1,081 | 3 | 3.35 | 1.7e-05 |
| Fig. 2 | d | 240530 | *RERJ1* | 776 | 3 | 3.62 | 1.5e-05 |
| Fig. 2 | e | 240508jar1 | *OsJAZ10* | 115 | 3 | 3.77 | 3.6e-04 |
| Fig. 2 | e | 240530 | *OsJAZ10* | 1,752 | 3 | 3.81 | 1.9e-06 |
| Fig. 3 | a | 240607 | *RERJ1* | 276 | 5 | 5.41 | 1.8e-06 |
| Fig. 3 | b | 240607 | *OsJAZ10* | 845 | 5 | 5.35 | 1.0e-07 |
| Fig. 3 | c | 240604 | *RERJ1* | 212 | 7 | 6.30 | 5.2e-07 |
| Fig. 3 | d | 240604 | *OsJAZ10* | 445 | 7 | 6.80 | 1.6e-08 |
| Fig. 4 | a | 240628 | *RERJ1* | 47.8 | 5 | 5.52 | 1.7e-04 |
| Fig. 4 | b | 240628 | *OsJAZ10* | 219 | 5 | 5.37 | 3.6e-06 |
| Fig. 4 | c | 240709 | *RERJ1* | 140 | 7 | 6.62 | 1.1e-06 |
| Fig. 4 | d | 240709 | *OsJAZ10* | 107 | 7 | 6.77 | 2.0e-06 |
| Fig. S1 | a | 240419 | *RERJ1* | 1,450 | 5 | 5.53 | 1.4e-08 |
| Fig. S1 | b | 240419 | *OsJAZ10* | 847 | 5 | 5.15 | 1.7e-07 |
| Fig. S1 | c | 240820 | *RERJ1* | 4,188 | 7 | 6.59 | 1.6e-11 |
| Fig. S1 | d | 240820 | *OsJAZ10* | 8,676 | 7 | 6.04 | 1.2e-11 |
| Fig. S1 | e | 240716 | *RERJ1* | 69.1 | 5 | 5.21 | 9.6e-05 |
| Fig. S1 | f | 240716 | *OsJAZ10* | 141 | 5 | 5.25 | 1.4e-05 |
| Fig. S1 | g | 240726 | *RERJ1* | 51.9 | 7 | 6.73 | 2.3e-05 |
| Fig. S1 | h | 240726 | *OsJAZ10* | 53.2 | 7 | 6.74 | 2.1e-05 |
| Fig. S4 | | 250718 | *OsJAZ10* | 22.5 | 7 | 6.53 | 4.1e-04 |

**Table S2 (c) Mean of every group of every experiment**

| Figure | Experiment | Gene or compound | Group | n | Mean | SE |
| --- | --- | --- | --- | --- | --- | --- |
| Fig. 1 | — | — | WT | 6 | 95.7 | 1.01 |
| Fig. 1 | — | — | *oscoi1b* | 6 | 91.1 | 1.01 |
| Fig. 1 | — | — | *oscoi2* | 6 | 4.57 | 1.32 |
| Fig. 1 | — | — | *oscoi1b oscoi2* | 6 | 8.25 | 1.26 |
| Fig. 2a | 231128 | JA | 0 min | 3 | 0 | 0 |
| Fig. 2a | 231128 | JA | 5 min | 3 | 0.162 | 0.047 |
| Fig. 2a | 231128 | JA | 15 min | 3 | 0.462 | 0.060 |
| Fig. 2a | 231128 | JA | 30 min | 3 | 0.491 | 0.061 |
| Fig. 2a | 231128 | JA | 60 min | 3 | 0.672 | 0.092 |
| Fig. 2a | 231128 | JA | 120 min | 3 | 0.318 | 0.038 |
| Fig. 2a | 231128 | JA-Ile_natural | 0 min | 3 | 0 | 0 |
| Fig. 2a | 231128 | JA-Ile_natural | 5 min | 3 | 0 | 0 |
| Fig. 2a | 231128 | JA-Ile_natural | 15 min | 3 | 0.376 | 0.065 |
| Fig. 2a | 231128 | JA-Ile_natural | 30 min | 3 | 0.573 | 0.046 |
| Fig. 2a | 231128 | JA-Ile_natural | 60 min | 3 | 0.204 | 0.031 |
| Fig. 2a | 231128 | JA-Ile_natural | 120 min | 3 | 0.019 | 0.003 |
| Fig. 2a | 240105 | JA | 0 min | 3 | 0 | 0 |
| Fig. 2a | 240105 | JA | 5 min | 3 | 0.091 | 0.015 |
| Fig. 2a | 240105 | JA | 15 min | 3 | 0.304 | 0.032 |
| Fig. 2a | 240105 | JA | 30 min | 3 | 0.332 | 0.070 |
| Fig. 2a | 240105 | JA | 60 min | 3 | 0.256 | 0.027 |
| Fig. 2a | 240105 | JA | 120 min | 3 | 0.226 | 0.039 |
| Fig. 2a | 240105 | JA-Ile_natural | 0 min | 3 | 0 | 0 |
| Fig. 2a | 240105 | JA-Ile_natural | 5 min | 3 | 0.027 | 0.006 |
| Fig. 2a | 240105 | JA-Ile_natural | 15 min | 3 | 0.372 | 0.047 |
| Fig. 2a | 240105 | JA-Ile_natural | 30 min | 3 | 0.805 | 0.180 |
| Fig. 2a | 240105 | JA-Ile_natural | 60 min | 3 | 0.229 | 0.041 |
| Fig. 2a | 240105 | JA-Ile_natural | 120 min | 3 | 0.060 | 0.004 |
| Fig. 2a | 240123 | JA | 0 min | 3 | 0 | 0 |
| Fig. 2a | 240123 | JA | 5 min | 3 | 0.323 | 0.059 |
| Fig. 2a | 240123 | JA | 15 min | 3 | 0.443 | 0.029 |
| Fig. 2a | 240123 | JA | 30 min | 3 | 0.401 | 0.024 |
| Fig. 2a | 240123 | JA | 60 min | 3 | 0.463 | 0.024 |
| Fig. 2a | 240123 | JA | 120 min | 3 | 0.158 | 0.016 |
| Fig. 2a | 240123 | JA-Ile_natural | 0 min | 3 | 0 | 0 |
| Fig. 2a | 240123 | JA-Ile_natural | 5 min | 3 | 0.151 | 0.038 |
| Fig. 2a | 240123 | JA-Ile_natural | 15 min | 3 | 0.834 | 0.091 |
| Fig. 2a | 240123 | JA-Ile_natural | 30 min | 3 | 0.909 | 0.035 |
| Fig. 2a | 240123 | JA-Ile_natural | 60 min | 3 | 0.223 | 0.049 |
| Fig. 2a | 240123 | JA-Ile_natural | 120 min | 3 | 0.040 | 0.012 |
| Fig. 2b–e | 240425 | *OsJAZ10* | WT, 0 min | 3 | 1.00 | 1.11 |
| Fig. 2b–e | 240425 | *OsJAZ10* | WT, 30 min | 3 | 57.7 | 1.14 |
| Fig. 2b–e | 240425 | *OsJAZ10* | *cpm2*, 0 min | 3 | 0.151 | 1.07 |
| Fig. 2b–e | 240425 | *OsJAZ10* | *cpm2*, 30 min | 3 | 8.05 | 1.12 |
| Fig. 2b–e | 240425 | *RERJ1* | WT, 0 min | 3 | 1.00 | 1.26 |
| Fig. 2b–e | 240425 | *RERJ1* | WT, 30 min | 3 | 2,632 | 1.04 |
| Fig. 2b–e | 240425 | *RERJ1* | *cpm2*, 0 min | 3 | 0.796 | 1.21 |
| Fig. 2b–e | 240425 | *RERJ1* | *cpm2*, 30 min | 3 | 446 | 1.15 |

| Figure | Experiment | Gene or compound | Group | n | Mean | SE |
| --- | --- | --- | --- | --- | --- | --- |
| Fig. 2b–e | 240508cpm2 | *OsJAZ10* | WT, 0 min | 3 | 1.00 | 1.33 |
| Fig. 2b–e | 240508cpm2 | *OsJAZ10* | WT, 30 min | 3 | 10.5 | 1.16 |
| Fig. 2b–e | 240508cpm2 | *OsJAZ10* | *cpm2*, 0 min | 3 | 0.017 | 1.22 |
| Fig. 2b–e | 240508cpm2 | *OsJAZ10* | *cpm2*, 30 min | 3 | 0.994 | 1.10 |
| Fig. 2b–e | 240508cpm2 | *RERJ1* | WT, 0 min | 3 | 1.00 | 1.45 |
| Fig. 2b–e | 240508cpm2 | *RERJ1* | WT, 30 min | 3 | 16.8 | 1.02 |
| Fig. 2b–e | 240508cpm2 | *RERJ1* | *cpm2*, 0 min | 3 | 0.004 | 1.17 |
| Fig. 2b–e | 240508cpm2 | *RERJ1* | *cpm2*, 30 min | 3 | 4.83 | 1.01 |
| Fig. 2b–e | 240508jar1 | *OsJAZ10* | WT, 0 min | 3 | 1.00 | 1.39 |
| Fig. 2b–e | 240508jar1 | *OsJAZ10* | WT, 30 min | 3 | 19.7 | 1.08 |
| Fig. 2b–e | 240508jar1 | *OsJAZ10* | *osjar1*, 0 min | 3 | 0.297 | 1.22 |
| Fig. 2b–e | 240508jar1 | *OsJAZ10* | *osjar1*, 30 min | 3 | 3.88 | 1.36 |
| Fig. 2b–e | 240508jar1 | *RERJ1* | WT, 0 min | 3 | 1.00 | 1.42 |
| Fig. 2b–e | 240508jar1 | *RERJ1* | WT, 30 min | 3 | 438 | 1.01 |
| Fig. 2b–e | 240508jar1 | *RERJ1* | *osjar1*, 0 min | 3 | 0.196 | 1.13 |
| Fig. 2b–e | 240508jar1 | *RERJ1* | *osjar1*, 30 min | 3 | 88.5 | 1.29 |
| Fig. 2b–e | 240530 | *OsJAZ10* | WT, 0 min | 3 | 1.00 | 1.08 |
| Fig. 2b–e | 240530 | *OsJAZ10* | WT, 30 min | 3 | 32.1 | 1.02 |
| Fig. 2b–e | 240530 | *OsJAZ10* | *osjar1*, 0 min | 3 | 0.493 | 1.06 |
| Fig. 2b–e | 240530 | *OsJAZ10* | *osjar1*, 30 min | 3 | 4.90 | 1.04 |
| Fig. 2b–e | 240530 | *RERJ1* | WT, 0 min | 3 | 1.00 | 2.97 |
| Fig. 2b–e | 240530 | *RERJ1* | WT, 30 min | 3 | 1,237 | 1.02 |
| Fig. 2b–e | 240530 | *RERJ1* | *osjar1*, 0 min | 3 | 0.355 | 1.25 |
| Fig. 2b–e | 240530 | *RERJ1* | *osjar1*, 30 min | 3 | 214 | 1.04 |
| Fig. 3 | 240607 | *RERJ1* | WT, 0 min | 3 | 1.00 | 1.23 |
| Fig. 3 | 240607 | *RERJ1* | WT, 30 min | 3 | 160 | 1.05 |
| Fig. 3 | 240607 | *RERJ1* | *oscoi1a oscoi1b*, 0 min | 3 | 0.208 | 1.27 |
| Fig. 3 | 240607 | *RERJ1* | *oscoi1a oscoi1b*, 30 min | 3 | 174 | 1.05 |
| Fig. 3 | 240607 | *RERJ1* | *oscoi2*, 0 min | 3 | 0.152 | 1.29 |
| Fig. 3 | 240607 | *RERJ1* | *oscoi2*, 30 min | 3 | 128 | 1.05 |
| Fig. 3 | 240607 | *OsJAZ10* | WT, 0 min | 3 | 1.00 | 1.14 |
| Fig. 3 | 240607 | *OsJAZ10* | WT, 30 min | 3 | 18.0 | 1.06 |
| Fig. 3 | 240607 | *OsJAZ10* | *oscoi1a oscoi1b*, 0 min | 3 | 0.396 | 1.17 |
| Fig. 3 | 240607 | *OsJAZ10* | *oscoi1a oscoi1b*, 30 min | 3 | 18.9 | 1.04 |
| Fig. 3 | 240607 | *OsJAZ10* | *oscoi2*, 0 min | 3 | 0.740 | 1.03 |
| Fig. 3 | 240607 | *OsJAZ10* | *oscoi2*, 30 min | 3 | 12.4 | 1.07 |
| Fig. 3 | 240604 | *RERJ1* | WT, 0 min | 3 | 1.00 | 1.66 |
| Fig. 3 | 240604 | *RERJ1* | WT, 30 min | 3 | 2,501 | 1.02 |
| Fig. 3 | 240604 | *RERJ1* | *oscoi1b*, 0 min | 3 | 3.06 | 1.59 |
| Fig. 3 | 240604 | *RERJ1* | *oscoi1b*, 30 min | 3 | 3,373 | 1.14 |
| Fig. 3 | 240604 | *RERJ1* | *oscoi1b oscoi2*, 0 min | 3 | 1.20 | 2.19 |
| Fig. 3 | 240604 | *RERJ1* | *oscoi1b oscoi2*, 30 min | 3 | 985 | 1.08 |
| Fig. 3 | 240604 | *RERJ1* | *oscoi2*, 0 min | 3 | 1.79 | 1.19 |
| Fig. 3 | 240604 | *RERJ1* | *oscoi2*, 30 min | 3 | 3,003 | 1.05 |
| Fig. 3 | 240604 | *OsJAZ10* | WT, 0 min | 3 | 1.00 | 1.09 |
| Fig. 3 | 240604 | *OsJAZ10* | WT, 30 min | 3 | 63.9 | 1.07 |
| Fig. 3 | 240604 | *OsJAZ10* | *oscoi1b*, 0 min | 3 | 1.87 | 1.33 |
| Fig. 3 | 240604 | *OsJAZ10* | *oscoi1b*, 30 min | 3 | 68.9 | 1.07 |
| Fig. 3 | 240604 | *OsJAZ10* | *oscoi1b oscoi2*, 0 min | 3 | 1.18 | 1.06 |
| Fig. 3 | 240604 | *OsJAZ10* | *oscoi1b oscoi2*, 30 min | 3 | 14.1 | 1.22 |

| Figure | Experiment | Gene or compound | Group | n | Mean | SE |
| --- | --- | --- | --- | --- | --- | --- |
| Fig. 3 | 240604 | *OsJAZ10* | *oscoi2*, 0 min | 3 | 1.39 | 1.10 |
| Fig. 3 | 240604 | *OsJAZ10* | *oscoi2*, 30 min | 3 | 57.2 | 1.07 |
| Fig. 4 | 240628 | *RERJ1* | WT, mock | 3 | 1.00 | 1.06 |
| Fig. 4 | 240628 | *RERJ1* | WT, JA | 3 | 5.85 | 1.11 |
| Fig. 4 | 240628 | *RERJ1* | *oscoi1a oscoi1b*, mock | 3 | 1.07 | 1.07 |
| Fig. 4 | 240628 | *RERJ1* | *oscoi1a oscoi1b*, JA | 3 | 5.37 | 1.15 |
| Fig. 4 | 240628 | *RERJ1* | *oscoi2*, mock | 3 | 0.914 | 1.09 |
| Fig. 4 | 240628 | *RERJ1* | *oscoi2*, JA | 3 | 0.879 | 1.12 |
| Fig. 4 | 240628 | *OsJAZ10* | WT, mock | 3 | 1.00 | 1.03 |
| Fig. 4 | 240628 | *OsJAZ10* | WT, JA | 3 | 5.28 | 1.10 |
| Fig. 4 | 240628 | *OsJAZ10* | *oscoi1a oscoi1b*, mock | 3 | 0.631 | 1.18 |
| Fig. 4 | 240628 | *OsJAZ10* | *oscoi1a oscoi1b*, JA | 3 | 4.52 | 1.03 |
| Fig. 4 | 240628 | *OsJAZ10* | *oscoi2*, mock | 3 | 0.669 | 1.06 |
| Fig. 4 | 240628 | *OsJAZ10* | *oscoi2*, JA | 3 | 1.26 | 1.12 |
| Fig. 4 | 240709 | *RERJ1* | WT, mock | 3 | 1.00 | 1.48 |
| Fig. 4 | 240709 | *RERJ1* | WT, JA | 3 | 5.79 | 1.08 |
| Fig. 4 | 240709 | *RERJ1* | *oscoi1b*, mock | 3 | 0.843 | 1.49 |
| Fig. 4 | 240709 | *RERJ1* | *oscoi1b*, JA | 3 | 6.28 | 1.15 |
| Fig. 4 | 240709 | *RERJ1* | *oscoi1b oscoi2*, mock | 3 | 0.100 | 1.11 |
| Fig. 4 | 240709 | *RERJ1* | *oscoi1b oscoi2*, JA | 3 | 0.303 | 1.06 |
| Fig. 4 | 240709 | *RERJ1* | *oscoi2*, mock | 3 | 0.722 | 1.85 |
| Fig. 4 | 240709 | *RERJ1* | *oscoi2*, JA | 3 | 3.00 | 1.34 |
| Fig. 4 | 240709 | *OsJAZ10* | WT, mock | 3 | 1.00 | 1.45 |
| Fig. 4 | 240709 | *OsJAZ10* | WT, JA | 3 | 9.12 | 1.11 |
| Fig. 4 | 240709 | *OsJAZ10* | *oscoi1b*, mock | 3 | 0.930 | 1.35 |
| Fig. 4 | 240709 | *OsJAZ10* | *oscoi1b*, JA | 3 | 8.52 | 1.09 |
| Fig. 4 | 240709 | *OsJAZ10* | *oscoi1b oscoi2*, mock | 3 | 0.380 | 1.07 |
| Fig. 4 | 240709 | *OsJAZ10* | *oscoi1b oscoi2*, JA | 3 | 0.890 | 1.07 |
| Fig. 4 | 240709 | *OsJAZ10* | *oscoi2*, mock | 3 | 0.806 | 1.47 |
| Fig. 4 | 240709 | *OsJAZ10* | *oscoi2*, JA | 3 | 4.00 | 1.09 |
| Fig. 5 | 241113 | JA | wounding | 3 | 0.302 | 0.017 |
| Fig. 5 | 241113 | JA | JA | 3 | 25.6 | 1.73 |
| Fig. 5 | 241113 | JA-Ile_natural | wounding | 3 | 0.625 | 0.028 |
| Fig. 5 | 241113 | JA-Ile_natural | JA | 3 | 0.464 | 0.030 |
| Fig. 5 | 241113 | JA-Ile_non-natural | wounding | 3 (0 detected) | 0 | 0 |
| Fig. 5 | 241113 | JA-Ile_non-natural | JA | 3 (0 detected) | 0 | 0 |
| Fig. S1 | 240419 | *RERJ1* | WT, 0 min | 3 | 1.00 | 1.13 |
| Fig. S1 | 240419 | *RERJ1* | WT, 30 min | 3 | 671 | 1.09 |
| Fig. S1 | 240419 | *RERJ1* | *oscoi1a oscoi1b*, 0 min | 3 | 0.627 | 1.07 |
| Fig. S1 | 240419 | *RERJ1* | *oscoi1a oscoi1b*, 30 min | 3 | 560 | 1.09 |
| Fig. S1 | 240419 | *RERJ1* | *oscoi2*, 0 min | 3 | 1.83 | 1.12 |
| Fig. S1 | 240419 | *RERJ1* | *oscoi2*, 30 min | 3 | 945 | 1.06 |
| Fig. S1 | 240419 | *OsJAZ10* | WT, 0 min | 3 | 1.00 | 1.02 |
| Fig. S1 | 240419 | *OsJAZ10* | WT, 30 min | 3 | 42.6 | 1.05 |
| Fig. S1 | 240419 | *OsJAZ10* | *oscoi1a oscoi1b*, 0 min | 3 | 0.880 | 1.26 |
| Fig. S1 | 240419 | *OsJAZ10* | *oscoi1a oscoi1b*, 30 min | 3 | 38.8 | 1.10 |
| Fig. S1 | 240419 | *OsJAZ10* | *oscoi2*, 0 min | 3 | 1.40 | 1.16 |
| Fig. S1 | 240419 | *OsJAZ10* | *oscoi2*, 30 min | 3 | 29.9 | 1.09 |
| Fig. S1 | 240820 | *RERJ1* | WT, 0 min | 3 | 1.00 | 1.03 |
| Fig. S1 | 240820 | *RERJ1* | WT, 30 min | 3 | 10,139 | 1.07 |

| Figure | Experiment | Gene or compound | Group | n | Mean | SE |
| --- | --- | --- | --- | --- | --- | --- |
| Fig. S1 | 240820 | *RERJ1* | *oscoi1b*, 0 min | 3 | 0.753 | 1.58 |
| Fig. S1 | 240820 | *RERJ1* | *oscoi1b*, 30 min | 3 | 8,469 | 1.06 |
| Fig. S1 | 240820 | *RERJ1* | *oscoi1b oscoi2*, 0 min | 3 | 0.596 | 1.27 |
| Fig. S1 | 240820 | *RERJ1* | *oscoi1b oscoi2*, 30 min | 3 | 6,087 | 1.05 |
| Fig. S1 | 240820 | *RERJ1* | *oscoi2*, 0 min | 3 | 0.959 | 1.87 |
| Fig. S1 | 240820 | *RERJ1* | *oscoi2*, 30 min | 3 | 9,698 | 1.17 |
| Fig. S1 | 240820 | *OsJAZ10* | WT, 0 min | 3 | 1.00 | 1.02 |
| Fig. S1 | 240820 | *OsJAZ10* | WT, 30 min | 3 | 104 | 1.07 |
| Fig. S1 | 240820 | *OsJAZ10* | *oscoi1b*, 0 min | 3 | 0.637 | 1.15 |
| Fig. S1 | 240820 | *OsJAZ10* | *oscoi1b*, 30 min | 3 | 85.0 | 1.00 |
| Fig. S1 | 240820 | *OsJAZ10* | *oscoi1b oscoi2*, 0 min | 3 | 1.00 | 1.02 |
| Fig. S1 | 240820 | *OsJAZ10* | *oscoi1b oscoi2*, 30 min | 3 | 33.1 | 1.05 |
| Fig. S1 | 240820 | *OsJAZ10* | *oscoi2*, 0 min | 3 | 1.12 | 1.16 |
| Fig. S1 | 240820 | *OsJAZ10* | *oscoi2*, 30 min | 3 | 75.9 | 1.16 |
| Fig. S1 | 240716 | *RERJ1* | WT, mock | 3 | 1.00 | 1.10 |
| Fig. S1 | 240716 | *RERJ1* | WT, JA | 3 | 3.12 | 1.04 |
| Fig. S1 | 240716 | *RERJ1* | *oscoi1a oscoi1b*, mock | 3 | 0.271 | 1.28 |
| Fig. S1 | 240716 | *RERJ1* | *oscoi1a oscoi1b*, JA | 3 | 3.90 | 1.08 |
| Fig. S1 | 240716 | *RERJ1* | *oscoi2*, mock | 3 | 0.195 | 1.17 |
| Fig. S1 | 240716 | *RERJ1* | *oscoi2*, JA | 3 | 1.18 | 1.72 |
| Fig. S1 | 240716 | *OsJAZ10* | WT, mock | 3 | 1.00 | 1.20 |
| Fig. S1 | 240716 | *OsJAZ10* | WT, JA | 3 | 3.01 | 1.18 |
| Fig. S1 | 240716 | *OsJAZ10* | *oscoi1a oscoi1b*, mock | 3 | 0.226 | 1.05 |
| Fig. S1 | 240716 | *OsJAZ10* | *oscoi1a oscoi1b*, JA | 3 | 3.48 | 1.08 |
| Fig. S1 | 240716 | *OsJAZ10* | *oscoi2*, mock | 3 | 0.252 | 1.15 |
| Fig. S1 | 240716 | *OsJAZ10* | *oscoi2*, JA | 3 | 1.30 | 1.35 |
| Fig. S1 | 240726 | *RERJ1* | WT, mock | 3 | 1.00 | 1.07 |
| Fig. S1 | 240726 | *RERJ1* | WT, JA | 3 | 3.37 | 1.10 |
| Fig. S1 | 240726 | *RERJ1* | *oscoi1b*, mock | 3 | 0.326 | 1.13 |
| Fig. S1 | 240726 | *RERJ1* | *oscoi1b*, JA | 3 | 3.34 | 1.14 |
| Fig. S1 | 240726 | *RERJ1* | *oscoi1b oscoi2*, mock | 3 | 0.038 | 1.98 |
| Fig. S1 | 240726 | *RERJ1* | *oscoi1b oscoi2*, JA | 3 | 0.111 | 1.17 |
| Fig. S1 | 240726 | *RERJ1* | *oscoi2*, mock | 3 | 0.200 | 1.49 |
| Fig. S1 | 240726 | *RERJ1* | *oscoi2*, JA | 3 | 0.532 | 1.12 |
| Fig. S1 | 240726 | *OsJAZ10* | WT, mock | 3 | 1.00 | 1.15 |
| Fig. S1 | 240726 | *OsJAZ10* | WT, JA | 3 | 5.58 | 1.16 |
| Fig. S1 | 240726 | *OsJAZ10* | *oscoi1b*, mock | 3 | 0.394 | 1.20 |
| Fig. S1 | 240726 | *OsJAZ10* | *oscoi1b*, JA | 3 | 5.12 | 1.19 |
| Fig. S1 | 240726 | *OsJAZ10* | *oscoi1b oscoi2*, mock | 3 | 0.122 | 1.23 |
| Fig. S1 | 240726 | *OsJAZ10* | *oscoi1b oscoi2*, JA | 3 | 0.300 | 1.14 |
| Fig. S1 | 240726 | *OsJAZ10* | *oscoi2*, mock | 3 | 0.277 | 1.13 |
| Fig. S1 | 240726 | *OsJAZ10* | *oscoi2*, JA | 3 | 1.64 | 1.07 |
| Fig. S2 | 240105 | JA | WT, 0 min | 3 | 0 | 0 |
| Fig. S2 | 240105 | JA | WT, 30 min | 3 | 0.687 | 0.039 |
| Fig. S2 | 240105 | JA | *oscoi1a oscoi1b*, 0 min | 3 | 0 | 0 |
| Fig. S2 | 240105 | JA | *oscoi1a oscoi1b*, 30 min | 3 | 0.379 | 0.041 |
| Fig. S2 | 240105 | JA | *oscoi2*, 0 min | 3 | 0 | 0 |
| Fig. S2 | 240105 | JA | *oscoi2*, 30 min | 3 | 0.653 | 0.068 |
| Fig. S2 | 240105 | JA-Ile_natural | WT, 0 min | 3 | 0 | 0 |
| Fig. S2 | 240105 | JA-Ile_natural | WT, 30 min | 3 | 0.625 | 0.041 |

| Figure | Experiment | Gene or compound | Group | n | Mean | SE |
|---|---|---|---|---|---|---|
| Fig. S2 | 240105 | JA-Ile_natural | *oscoi1a oscoi1b*, 0 min | 3 | 0 | 0 |
| Fig. S2 | 240105 | JA-Ile_natural | *oscoi1a oscoi1b*, 30 min | 3 | 0.418 | 0.061 |
| Fig. S2 | 240105 | JA-Ile_natural | *oscoi2*, 0 min | 3 | 0 | 0 |
| Fig. S2 | 240105 | JA-Ile_natural | *oscoi2*, 30 min | 3 | 0.829 | 0.096 |
| Fig. S2 | 240116 | JA | WT, 0 min | 3 | 0 | 0 |
| Fig. S2 | 240116 | JA | WT, 30 min | 3 | 0.100 | 0.017 |
| Fig. S2 | 240116 | JA | *oscoi1a oscoi1b*, 0 min | 3 | 0 | 0 |
| Fig. S2 | 240116 | JA | *oscoi1a oscoi1b*, 30 min | 3 | 0.290 | 0.058 |
| Fig. S2 | 240116 | JA | *oscoi2*, 0 min | 3 | 0 | 0 |
| Fig. S2 | 240116 | JA | *oscoi2*, 30 min | 3 | 0.278 | 0.058 |
| Fig. S2 | 240116 | JA-Ile_natural | WT, 0 min | 3 | 0 | 0 |
| Fig. S2 | 240116 | JA-Ile_natural | WT, 30 min | 3 | 0.282 | 0.058 |
| Fig. S2 | 240116 | JA-Ile_natural | *oscoi1a oscoi1b*, 0 min | 3 | 0 | 0 |
| Fig. S2 | 240116 | JA-Ile_natural | *oscoi1a oscoi1b*, 30 min | 3 | 0.927 | 0.246 |
| Fig. S2 | 240116 | JA-Ile_natural | *oscoi2*, 0 min | 3 | 0 | 0 |
| Fig. S2 | 240116 | JA-Ile_natural | *oscoi2*, 30 min | 3 | 1.20 | 0.210 |
| Fig. S2 | 240620 | JA | WT, 0 min | 3 | 0 | 0 |
| Fig. S2 | 240620 | JA | WT, 30 min | 3 | 0.320 | 0.005 |
| Fig. S2 | 240620 | JA | *oscoi1b*, 0 min | 3 | 0 | 0 |
| Fig. S2 | 240620 | JA | *oscoi1b*, 30 min | 3 | 0.356 | 0.032 |
| Fig. S2 | 240620 | JA | *oscoi1b oscoi2*, 0 min | 3 | 0 | 0 |
| Fig. S2 | 240620 | JA | *oscoi1b oscoi2*, 30 min | 3 | 0.297 | 0.014 |
| Fig. S2 | 240620 | JA | *oscoi2*, 0 min | 3 | 0 | 0 |
| Fig. S2 | 240620 | JA | *oscoi2*, 30 min | 3 | 0.352 | 0.010 |
| Fig. S2 | 240620 | JA-Ile_natural | WT, 0 min | 3 | 0 | 0 |
| Fig. S2 | 240620 | JA-Ile_natural | WT, 30 min | 3 | 0.711 | 0.048 |
| Fig. S2 | 240620 | JA-Ile_natural | *oscoi1b*, 0 min | 3 | 0 | 0 |
| Fig. S2 | 240620 | JA-Ile_natural | *oscoi1b*, 30 min | 3 | 0.741 | 0.078 |
| Fig. S2 | 240620 | JA-Ile_natural | *oscoi1b oscoi2*, 0 min | 3 | 0 | 0 |
| Fig. S2 | 240620 | JA-Ile_natural | *oscoi1b oscoi2*, 30 min | 3 | 0.723 | 0.040 |
| Fig. S2 | 240620 | JA-Ile_natural | *oscoi2*, 0 min | 3 | 0 | 0 |
| Fig. S2 | 240620 | JA-Ile_natural | *oscoi2*, 30 min | 3 | 0.830 | 0.049 |
| Fig. S3 | 241119 | JA | unwounded | 3 (0 detected) | 0 | 0 |
| Fig. S3 | 241119 | JA | wounding | 3 | 0.558 | 0.059 |
| Fig. S3 | 241119 | JA | mock | 3 (0 detected) | 0 | 0 |
| Fig. S3 | 241119 | JA | JA | 3 | 38.2 | 5.25 |
| Fig. S3 | 241119 | JA-Ile_natural | unwounded | 3 (0 detected) | 0 | 0 |
| Fig. S3 | 241119 | JA-Ile_natural | wounding | 3 | 0.663 | 0.149 |
| Fig. S3 | 241119 | JA-Ile_natural | mock | 3 (0 detected) | 0 | 0 |
| Fig. S3 | 241119 | JA-Ile_natural | JA | 3 | 0.783 | 0.015 |
| Fig. S3 | 241119 | JA-Ile_non-natural | unwounded | 3 (0 detected) | 0 | 0 |
| Fig. S3 | 241119 | JA-Ile_non-natural | wounding | 3 (0 detected) | 0 | 0 |
| Fig. S3 | 241119 | JA-Ile_non-natural | mock | 3 (0 detected) | 0 | 0 |
| Fig. S3 | 241119 | JA-Ile_non-natural | JA | 3 (2 detected) | 0.012 | 0.006 |
| Fig. S4 | 250718 | *OsJAZ10* | WT, 0 h | 3 | 1.00 | 1.26 |
| Fig. S4 | 250718 | *OsJAZ10* | WT, 24 h | 3 | 3.79 | 1.18 |
| Fig. S4 | 250718 | *OsJAZ10* | *oscoi1b*, 0 h | 3 | 0.789 | 1.23 |
| Fig. S4 | 250718 | *OsJAZ10* | *oscoi1b*, 24 h | 3 | 3.00 | 1.04 |
| Fig. S4 | 250718 | *OsJAZ10* | *oscoi2*, 0 h | 3 | 0.830 | 1.12 |
| Fig. S4 | 250718 | *OsJAZ10* | *oscoi2*, 24 h | 3 | 2.47 | 1.17 |

| Figure | Experiment | Gene or compound | Group | n | Mean | SE |
| --- | --- | --- | --- | --- | --- | --- |
| Fig. S4 | 250718 | *OsJAZ10* | *oscoi1b oscoi2*, 0 h | 3 | 0.865 | 1.12 |
| Fig. S4 | 250718 | *OsJAZ10* | *oscoi1b oscoi2*, 24 h | 3 | 1.23 | 1.16 |

Welch's t-test was two-sided. The Holm correction was applied to the comparisons of one panel of one experiment as one family; where a panel lists more than one experiment (Fig. 2b–e and Fig. S2a), the experiments were corrected separately. In Fig. 5 and Fig. S3 the family was the whole figure.

"Shown" in (a) indicates whether the experiment is the one plotted in the figure named in the first column. The independent repeats of Fig. 3 and Fig. 4 are themselves plotted, in Fig. S1, and are listed here under that figure; the repeats of the other figures are given here only.

Fold change or ratio is the mean of the second group divided by that of the first, on the scale analyzed.

Gene expression was analyzed as log2(2^-ddCt); the mean is the geometric mean relative to the control samples of the wild type of the same experiment and gene, and the SE is the geometric SE.

Jasmonates were analyzed untransformed, in ng per mg fresh weight; the mean is the arithmetic mean and the SE the ordinary SE. Fertility (Fig. 1b) was analyzed on the natural-log scale and is given as the geometric mean with the geometric SE.

A comparison was not made when one of the two groups was below the detection limit in every replicate ("not tested"). In (c), "n" is the number of biological replicates; a replicate in which the compound was not detected was counted as zero in the mean, and where that happened the number of replicates in which it was detected is given in brackets.

*$P < 0.05$, **$P < 0.01$; ns, not significant. The column "P (Holm)" gives the adjusted value on which the significance is based.

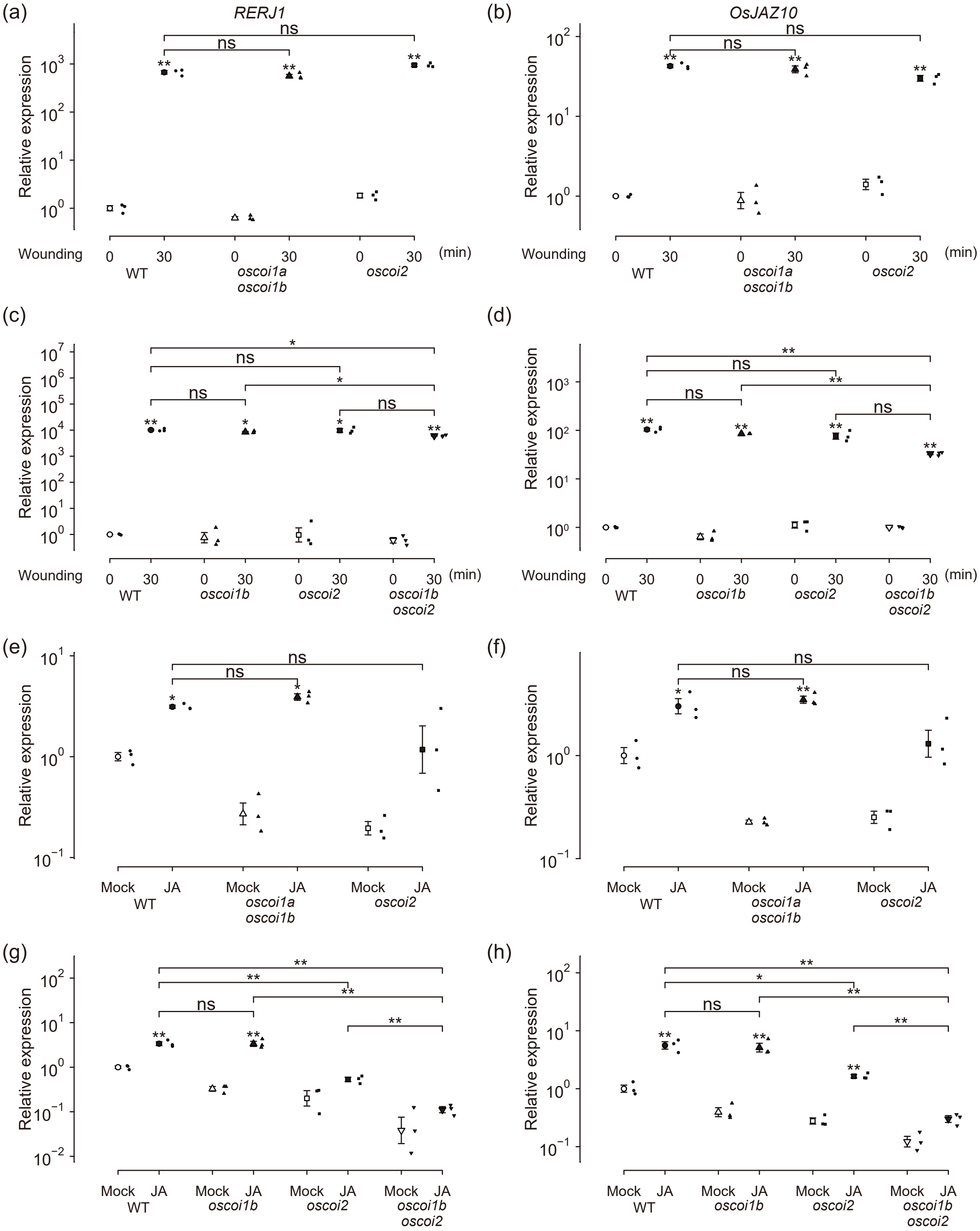


**Fig. S1.** Independent repeats of the experiments shown in Fig. 3 and Fig. 4.
(a–d) Leaf segments were wounded and sampled 0 and 30 min later, as in Fig. 3. (e–h) Leaf disks were floated on distilled water containing 100 μM (±)-JA (JA) or 0.1% DMSO (Mock) and sampled 30 min later, as in Fig. 4.
(a, b) WT, *oscoi1a oscoi1b*, and *oscoi2*. (c, d) WT, *oscoi1b*, *oscoi2*, and *oscoi1b oscoi2*. (e, f) WT, *oscoi1a oscoi1b*, and *oscoi2*. (g, h) WT, *oscoi1b*, *oscoi2*, and *oscoi1b oscoi2*. *RERJ1* (a, c, e, g) and *OsJAZ10* (b, d, f, h).
Open symbols, 0 min or mock; filled symbols, 30 min or JA; small symbols, the individual replicates. Transcript levels were normalized to *OsUBQ* and are expressed relative to the geometric mean of the control samples of the wild type of the same experiment; note the logarithmic scale. Points show geometric means and error bars show the SE on the $\log_2$ scale, back-transformed to the original scale (n = 3 biological replicates). Asterisks and brackets are as in Fig. 3 and Fig. 4 (Welch’s *t*-test on ΔCt with Holm correction within each panel; *$P < 0.05$, **$P < 0.01$; ns, not significant). Asterisks above the treated points are shown only where the comparison was significant. Each panel is an experiment independent of the corresponding panel of the main figure, has its own axis and was analyzed in exactly the same way; the exact *P* values are in Table S2.

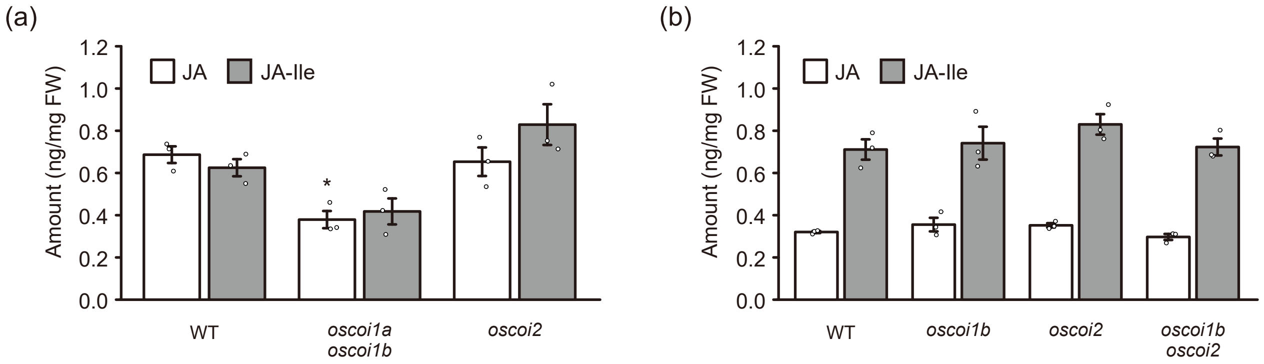



**Fig. S2.** JA and natural JA-Ile 30 min after wounding in the *COI* mutants.
(a) WT, *oscoi1a oscoi1b*, and *oscoi2*.
(b) WT, *oscoi1b*, *oscoi2*, and *oscoi1b oscoi2*.
Open bars, JA; filled bars, natural JA-Ile. Leaf segments were wounded and sampled 30 min later; neither compound was detected at 0 min in any genotype. Bars show means ± SE and the small symbols the individual replicates ($n = 3$ biological replicates). The asterisk indicates a difference from the wild type (Welch’s *t*-test with Holm correction within each panel, both compounds forming one family; $*P < 0.05$); comparisons without an asterisk were not significantly different from the wild type, and the exact *P* values of all comparisons, including the independent experiment for (a), are given in Table S2; for the genotypes in (b) a single experiment was performed.

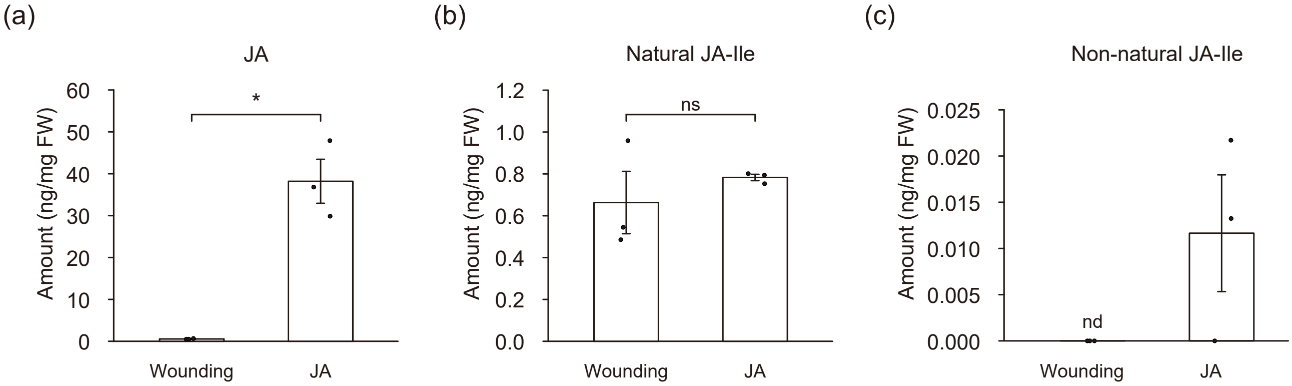


**Fig. S3.** Accumulation of JA, natural JA-Ile, and non-natural JA-Ile after wounding and JA treatment in an independent experiment.

(a) JA. (b) Natural JA-Ile. (c) Non-natural JA-Ile.

Leaf segments of the wild type were wounded and sampled 30 min later, and leaf disks of the wild type were floated on distilled water containing 100 µM (±)-JA and sampled 30 min later. Bars show means ± SE and the small symbols the individual replicates (n = 3 biological replicates). Brackets indicate the comparison between the two treatments (Welch’s *t*-test with Holm correction within the figure; *$P < 0.05$; ns, not significant); the exact $P$ values are given in Table S2. None of the three compounds was detected in unwounded leaf segments or in leaf disks floated on the control solution containing 0.1% DMSO, and those groups are not plotted. nd, not detected. Non-natural JA-Ile, the unresolved peak of (+)-JA-Ile and (−)-7-*iso*-JA-Ile that can be formed from the non-natural enantiomer present in the racemic (±)-JA applied (see Materials and methods), was detected in two of the three JA-treated replicates and in no sample after wounding, so the two treatments were not compared for this compound; it was not detected in any sample of the experiment shown in Fig. 5. This is a single experiment; the same comparison is shown in Fig. 5.

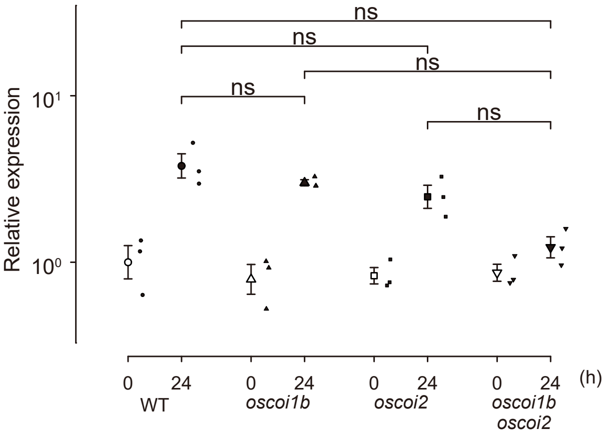


**Fig. S4.** *OsJAZ10* expression 24 h after wounding in the *COI* mutants.
Leaf segments were prepared and wounded as in Fig. 3 but sampled 24 h instead of 30 min after the treatment. Transcript levels were normalized to *OsUBQ* and are expressed relative to the geometric mean of the wild type at 0 h, which was set to 1; note the logarithmic scale. Open symbols, 0 h; filled symbols, 24 h; small symbols, the individual replicates. Points show geometric means and error bars show the SE on the $\log_2$ scale, back-transformed to the original scale (n = 3 biological replicates). The brackets show the comparisons between genotypes at 24 h, and a symbol above a 24-h point would show the comparison with 0 h (Welch's *t*-test on ΔCt with Holm correction within the panel, nine comparisons; ns, not significant). No comparison was significant after the correction, so no symbol is shown above the 24-h points, although the groups differed overall (Welch's ANOVA, $P = 0.0004$). This experiment was performed once; the individual $P$ values are given in Table S2. RERJ1 was not examined at this time point, because its transcript returns to the basal level within 2 h after wounding (Kiribuchi et al. 2005).
